# Geometric and non-geometric contributions to cortex-wide responses following local neural perturbation

**DOI:** 10.64898/2026.12.20.775630

**Authors:** Lachlan H.W. Hamilton, Nathan J. Stevenson, James C. Pang, Sina Mansour L., Richa Phogat, Sebastien Naze, Andrew Zalesky, Michael Breakspear, Silvia Casarotto, Timo Nieminen, Hsiang-Yuan Lin, Mario Rosanova, Luca Cocchi, James A. Roberts

## Abstract

Cortical activity arises from the interplay between local cytoarchitecture, long-range connectivity, and global geometry. From these principles, neural field theory derives wave equations that accurately reconstruct time-averaged task and resting-state cortical dynamics. However, it remains unclear to what extent this theory explains cortex-wide spatiotemporal responses to focal cortical inputs. Here, we use a corticothalamic neural field model to investigate whether waves shaped by cortical geometry can reproduce electroencephalographic responses to transcranial magnetic stimulation (TMS-EEG). We observed that each stimulation location elicited a distinct whole-cortex response in space and time. We found that the model accurately predicts the distinct spatial patterns excited by a given stimulus target, and that damped waves form an efficient spatiotemporal basis for TMS-evoked responses. However, the temporal evolution of TMS-evoked responses systematically departs from the model predictions, exhibiting more complex frequency-wavelength relationships and stimulation-site-specific dynamics that we disentangle from purely geometric propagation. Our spatial findings provide a means for clinically relevant neurostimulation protocols to target specific cortical areas, while our temporal findings identify the need for more accurate models that explain how local alterations in neuronal dynamics propagate throughout the brain.

## Introduction

Despite extensive study, the core principles governing the propagation of signals across the brain remain incompletely understood^1–3^. A common approach has been to model stimulation-evoked activity as spreading through a network of discrete brain regions connected by white-matter pathways, with propagation governed by interactions through the connectome^2,4–8^. These network-based models have identified mechanisms that shape local cortical responses and their effects on anatomically connected regions^1–3,5,8^. However, these models are high dimensional and hence necessarily complex.

Neural field theory (NFT) offers a complementary, continuum-based framework for understanding large-scale brain dynamics. Derived from the empirically observed^9^ exponential-decay of cortico-cortical connection strength with distance, NFT approximates the cortex as a smooth neural sheet in which macroscale patterns of activity propagate as waves whose properties derive from cytoarchitectural properties of the cortex, such as axonal length, conduction speed, and the balance of local excitation and inhibition^10^. Computationally, brain wave-based activity^11,12^ can be described by continuous neural field theory^13^, and large-scale dynamics constrained by cortical geometry^14^, with cortico-thalamic interactions shaping frequency content. Despite their low dimensionality and minimal parameterization, NFT models have successfully reproduced key features of brain activity, including spectral responses^15,16^ and local evoked potentials^17,18^.

For brain activity constrained to the cortical surface it is convenient to decompose spatiotemporal dynamics using the eigenmodes (or modes) of the system. These are a set of spatial patterns that are determined by the geometry and form a spatial basis set. NFT predicts how these modes evolve in time as damped waves. Recent work suggests that these cortical modes provide a parsimonious basis for explaining time-averaged large-scale functional organization^19^. However, it remains unknown whether these geometry-based wave dynamics can explain the spatiotemporal evolution of cortical activity following perturbations. Resolving this issue would help adjudicate whether eigenmodes provide a functionally meaningful low-dimensional basis for brain dynamics beyond a descriptive decomposition. A causal time-resolved wave equation could predict the propagation of activity after an external input and could therefore provide a principled framework for selecting cortical targets to engage specific large-scale activity patterns, and thus assist designing therapeutic neuromodulation strategies and understanding remote functional consequences of focal brain lesions^20^.

Here, we test whether a cortical wave equation can account for the propagation of activity evoked by localised brain stimulation. We analysed cortical electroencephalography (EEG) recordings of responses to single-pulse transcranial magnetic stimulation (TMS) delivered to frontal, parietal, and occipital cortical regions^21^. We derived theoretically motivated measures of spatial, temporal, and spatiotemporal adherence to geometry-driven waves and compared empirical results to *in silico* simulations generated using a well-validated corticothalamic NFT model^14^. This approach allowed us to evaluate core predictions of NFT regarding whole-brain response to local perturbations by comparing space, time, and frequency perspectives.

## Results

### Overview

NFT provides a causal model that predicts the precise spatiotemporal evolution of cortical signals using wave dynamics. Therefore, this work evaluated three core predictions of NFT (Fig. 1) regarding whole-brain responses to local perturbations: (i) eigenmode responses depend on the spatial location of the local stimulation, (ii) eigenmodes and damped waves accurately decompose spatiotemporal cortical responses, and (iii) damped cortical waves and linear thalamic feedback explain eigenmode responses to TMS. To test these predictions, we compared relative eigenmode contribution with stimulation location (i), applied a spatiotemporal decomposition (Orthogonal Matching Pursuit) using eigenmodes and damped waves spanning a range of oscillatory frequencies (ii), and observed the temporal evolution of eigenmode weights (iii). These tests were applied to both empirical TMS-EEG data, and NFT simulations designed to share the same spatial and temporal sampling for direct comparison.

**Figure 1:**
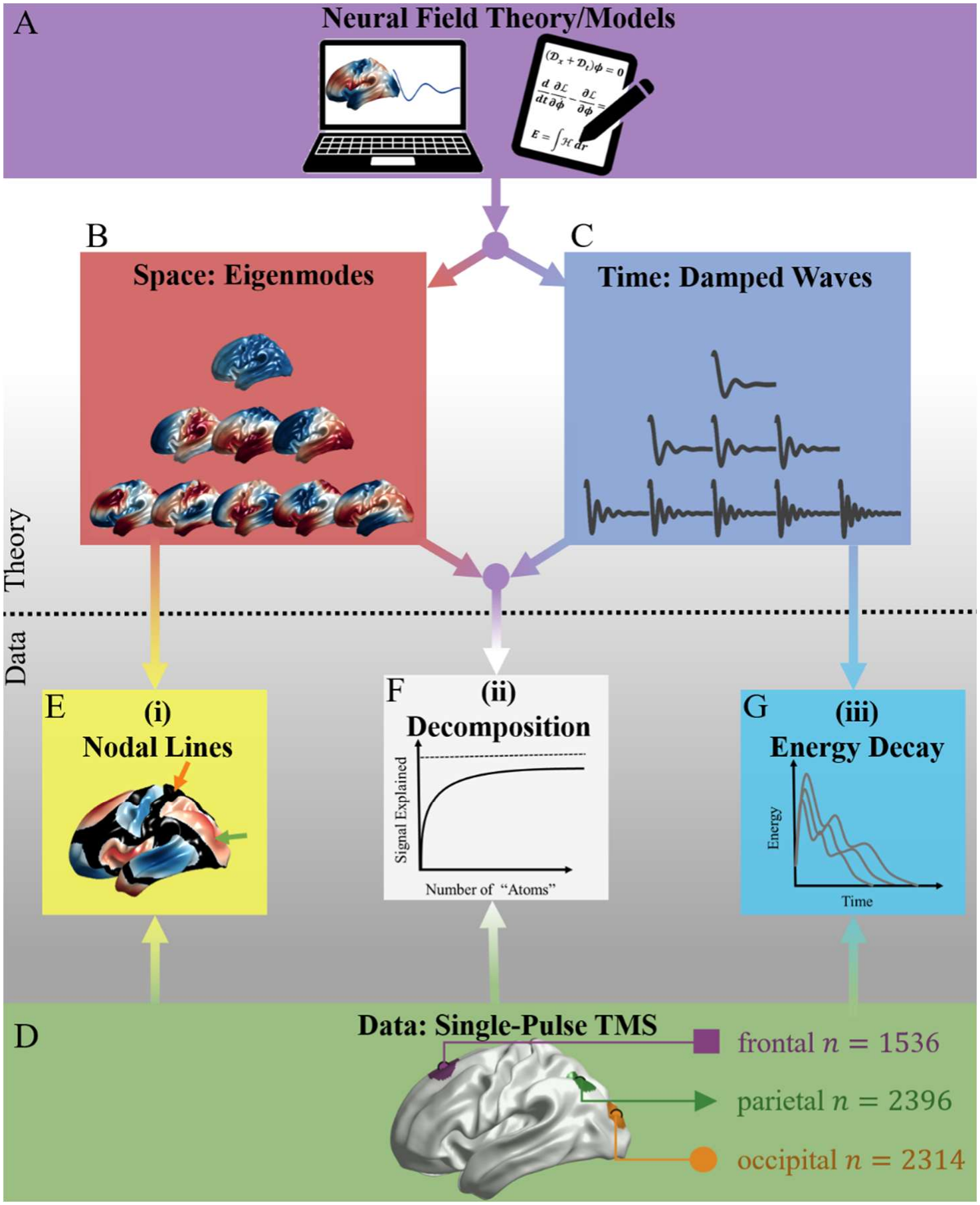
Neural field theory (NFT) principles observed in cortical responses to brain-stimulation. **A-C.** NFT provides a parsimonious framework for modelling cortical activity using wave equations that can be split into independent spatial solutions, called eigenmodes (**B**), and their temporal responses, which are a sum of damped waves (**C**). **D**. Electrophysiological recordings of cortical responses following local neural perturbations can be used to test the spatial and temporal predictions of NFT. In the current study, we used a dataset^21^ comprising thousands of responses to transcranial magnetic stimulation (TMS) delivered to three different cortical regions: occipital, parietal, and frontal. **E-G:** By constructing time-averaged responses, we can formulate hypotheses to assess the theoretical predictions: (i) distinct eigenmodes can be targeted by aligning high-amplitude regions with the stimulation site, (ii) spatiotemporal cortical responses can be decomposed into spatial modes responding as a sum of damped waves, and (iii) damped wave decay and thalamic feedback explain how eigenmodes respond to TMS.

### TMS-EEG dataset

We analysed cortical responses to brain stimulation in simultaneous TMS-EEG data from Rosanova et al., 2009^21^ (see Methods and Supplementary Information). Each participant (n = 6) had TMS applied to three different sites (occipital, parietal, and frontal). We extracted TMS responses (until 300 ms after stimulation) from source-reconstructed neural activity fields on the cortex *ϕ*_*j*_(***r***, *t*) (for single trial *j* at every location ***r***, and time t) and created grand-averages for response to each stimulus location (N=2314, 2396, 1536 trials in occipital, parietal, and frontal respectively). We observed that the elicited responses were distinct in space, time, and frequency between the stimulation locations (Fig. 2).

**Figure 2:**
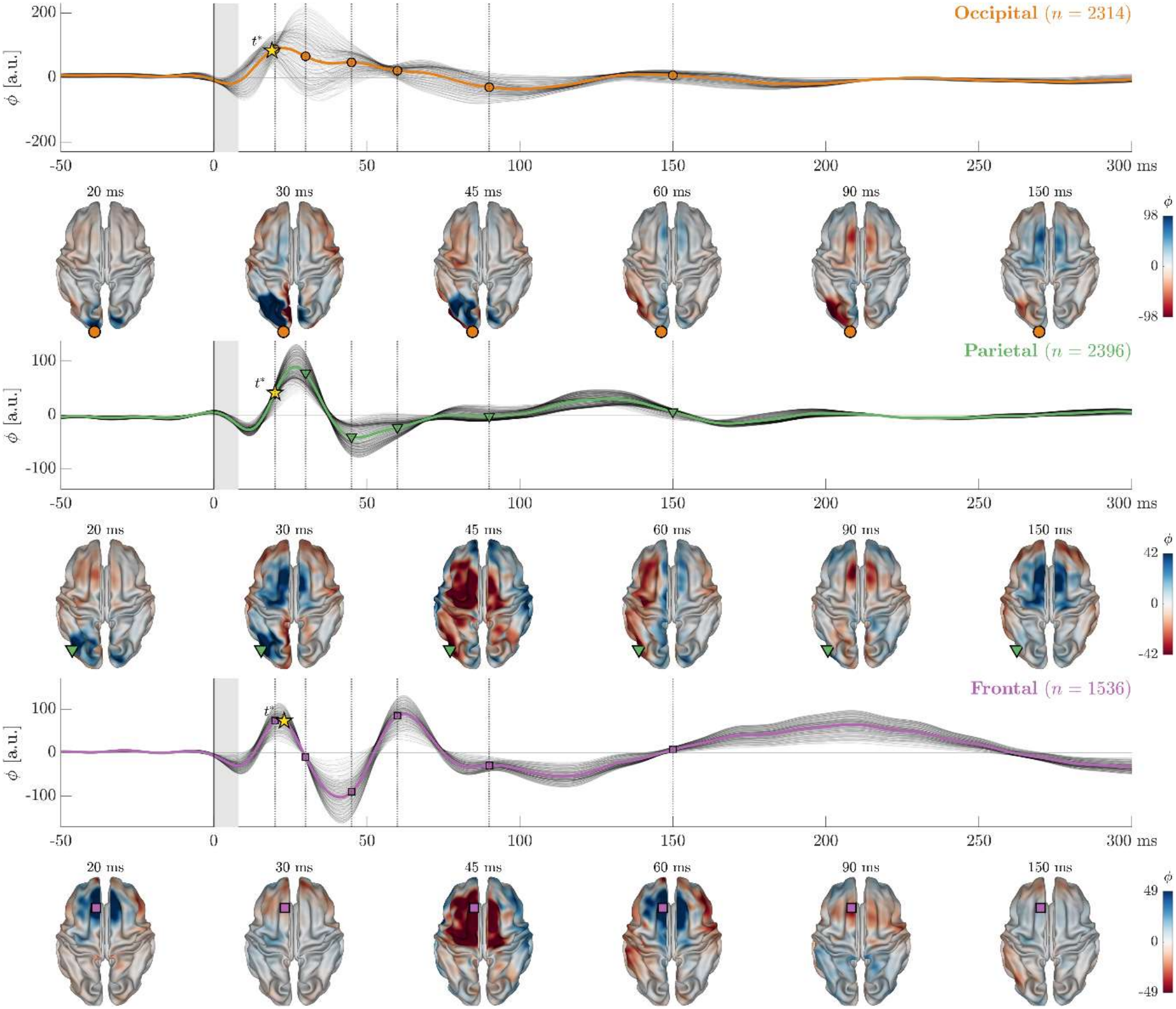
Cortical responses to TMS differ by stimulation site in both spatial and temporal evolution. Grand-average for individual trials of source-reconstructed EEG response to TMS given to occipital (n=2314), parietal (n=2396) and frontal (n=1536) regions. **Time-series**: Local activity within 10 mm of the stimulation site after stimulation (t=0). Grey lines are all vertices within the 10 mm region; coloured lines are their average. Grey shaded window marks the TMS artefact (0-8 ms). Dotted lines and coloured markers mark the times chosen for the surface maps below. The gold star marks t*, the analysis start time used in the following analyses (19, 20 and 23 ms). **Surface maps:** Activity map of activity at 20, 30, 45, 60, 90 and 150 ms after the pulse. Coloured marker shows the estimated stimulation site.

### NFT simulations for *in silico* predictions

To compare the empirical spatiotemporal evolution after TMS with geometry-driven propagation governed by NFT principles, we established simulations of geometry-driven activity as an *in silico* baseline. To achieve this, we adapted a recent implementation^19^ of a corticothalamic NFT model (Robinson model^14^, Fig. 3**A**) that includes geometric propagation and thalamic feedback^22^ and allows simulation of spatially and temporally discrete external input. The output of these simulations yields the cortical activity field *ϕ*(***r***, *t*), corresponding to neural activity at each location ***r*** and time *t*. The simulations were run on the same Freesurfer-derived cortical surface and with the same temporal sampling as the empirical data (Methods), allowing us to use an identical analysis pipeline for *in vivo* and *in silico* data.

**Figure 3:**
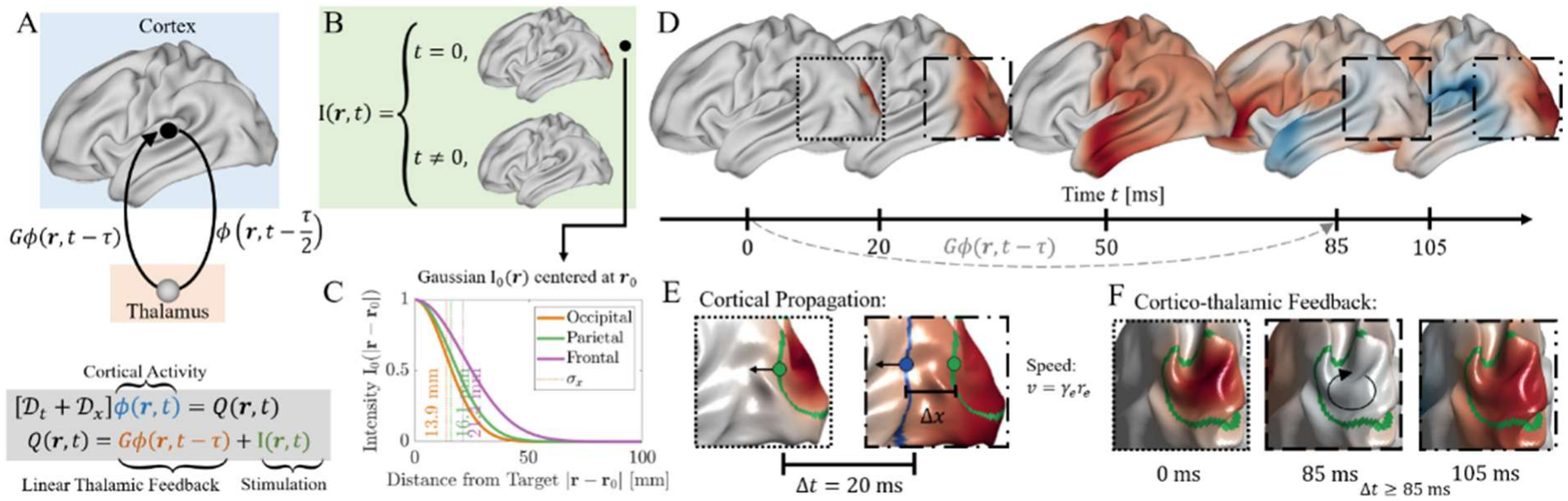
NFT model of cortical propagation with linear thalamic feedback. **A.** Schematic of the cortico-thalamic model, where each cortical vertex at location ***r*** connects to the thalamus. The thalamus returns neural signals to the cortex after time *τ*, amplified by a gain *G*. The NFT differential equations governing the cortical activity field *ϕ*(***r***, *t*) include a source field *Q*(***r***, *t*) split into endogenous thalamic feedback and an external stimulation (TMS) component I(***r***, *t*). **B**. Stimulation I(***r***, *t*) is represented by the surface activity given by a Gaussian kernel applied as an impulse at *t* = 0 (red activity). **C**. Gaussian kernel with reported spatial scale *σ*_*x*_ range: 13.9-21.4 mm (vertical line with text) as fitted to each stimulus location (Supplementary Fig. 1). **D**. Example of time-resolved (five different times shown) evolution of activity following occipital TMS delivered at *t* = 0. The grey arrow highlights the first instance of thalamic feedback. Colours reflect increased (red) and decreased (blue) activity (mean firing rates), reflecting source-reconstructed EEG. Black squares denote the areas shown in panels **E** and **F**, matched by line styles. **E**. Cortical propagation produces wave-like dynamics, with the signal travelling as a dispersing wave front. Contours mark the locations where the signal is a third of the maximum at 0 ms (green) and at 20 ms (blue). **F**. The cortico-thalamic feedback re-injects the cortical signal at each point in space from *τ* = 85 ms earlier back onto the cortex with an amplitude modification *G*.

The corticothalamic model predicts the spatiotemporal evolution of cortical signals after the initial TMS pulse (Fig. 3**B**, Methods). We fitted a 3d Gaussian kernel to the spatial map of the initial pulse in each location, taken as the first peak in the global signal response for the empirical data (Fig. 3**C**, time of first peak in response *t*\* = 19 ms, 20 ms, 23 ms for occipital, parietal, and frontal, respectively; see Supplementary Fig. 1) and applied at *t* = 0 in the *in silico* simulations (Fig. 3**D**). According to the model, TMS-evoked signals propagate via two mechanisms: continuous propagation across the cortical surface (Fig. 3**E**) and delayed (∼85 ms) thalamic feedback (Fig. 3**F**), constrained by four physiologically derived parameters *p* ∈ (*γ*_*e*_, *r*_*e*_, *τ, G*). For cortical propagation, signal decay is captured by the effective damping rate *γ*_*e*_, and mean axonal velocity (*v*_*e*_ = *γ*_*e*_ *r*_*e*_) is the product of the damping rate and the characteristic axonal range (*r*_*e*_). In NFT, the connectivity kernel implicit in the damped wave equation accounts for isotropic, background long-range connections, but omits specific long-range cortico-cortical feedback loops. For the thalamic feedback, the returning signal term *Gϕ*(***r***, *t* − *τ*) is governed by the mean cortico-thalamic loop axonal time delay, *τ*, and a cortico-thalamic gain term *G* (Methods). For all simulations, we used *r*_*e*_ = 84 mm, *γ*_*e*_ = 25 s^−1^, *τ* = 85 ms, and *G* = 0.88, combining fitted values of *γ*_*e*_ (Supplementary Fig. 2), with previously published and validated values for all other parameters^14^. The model generated three simulations of spatiotemporal propagation up to 250 ms post-stimulation, one each for the occipital, parietal, and frontal stimulated regions.

### Spatial eigenmode decomposition of source-reconstructed EEG

NFT predicts that macroscopic dynamics can be understood as a collection of specific spatial patterns, called eigenmodes, undergoing temporal evolution governed by a wave equation. We measured the eigenmode (or ‘mode’) time-series by applying an eigenmode decomposition (Methods) to the spatiotemporal data from each *empirical* source-reconstructed EEG and *in silico* activity field. We found that the eigenmode decomposition enables an efficient representation of the EEG data, maintaining a high spatial correlation between original data and eigenmode reconstruction (*r* > 0.9, averaged across time points). Both empirical data and modelled signals can be reconstructed by the first 75 modes (Supplementary Fig. 3) with more than 90% accuracy (i.e., 81% of variance explained). This efficiency is comparable to that observed in studies involving functional magnetic resonance imaging (fMRI) scans^19^. This shows that, as has been established for time-averaged fMRI, cortical eigenmodes have sufficiently high reconstruction accuracy to describe EEG cortical activity in a low-dimensional space, justifying a truncation to the first 75 modes (which we index by *μ* ≤ 75) for analysis. However, the efficient reconstruction at each time point does not automatically imply that an underlying NFT model can explain the observed cortical dynamics induced by local, TMS-induced changes in neural activity. Hence, we sought to compare the model’s spatiotemporal predictions to the data. We started by exploring whether geometry explains the distinct responses observed across different stimulation locations.

### Mode-stimulus alignment to target specific modes

We explored whether the set of initially excited modes in each location relates to the topography of the stimulation — a key feature of wave dynamics. Mode topography can be understood by considering that each mode (except the first) has locations of zero amplitude, called the *nodal set*. The nodal set divides the cortex into separate regions, called *nodal domains* (Fig. 4**A**). Each nodal domain contains activity of the same sign (i.e., positive or negative). If a unipolar (single sign) stimulus pattern is aligned with a single domain, the signals will add together and produce a strong response (Fig. 4**B**). Conversely, if a stimulus pattern spans multiple domains of opposing signs or falls within the nodal set itself, the response is expected to be weak (Fig. 4**B-C**). This is a key principle ubiquitous throughout systems with underlying wave dynamics and allows the prediction of which modes will be active based on initial conditions.

**Figure 4:**
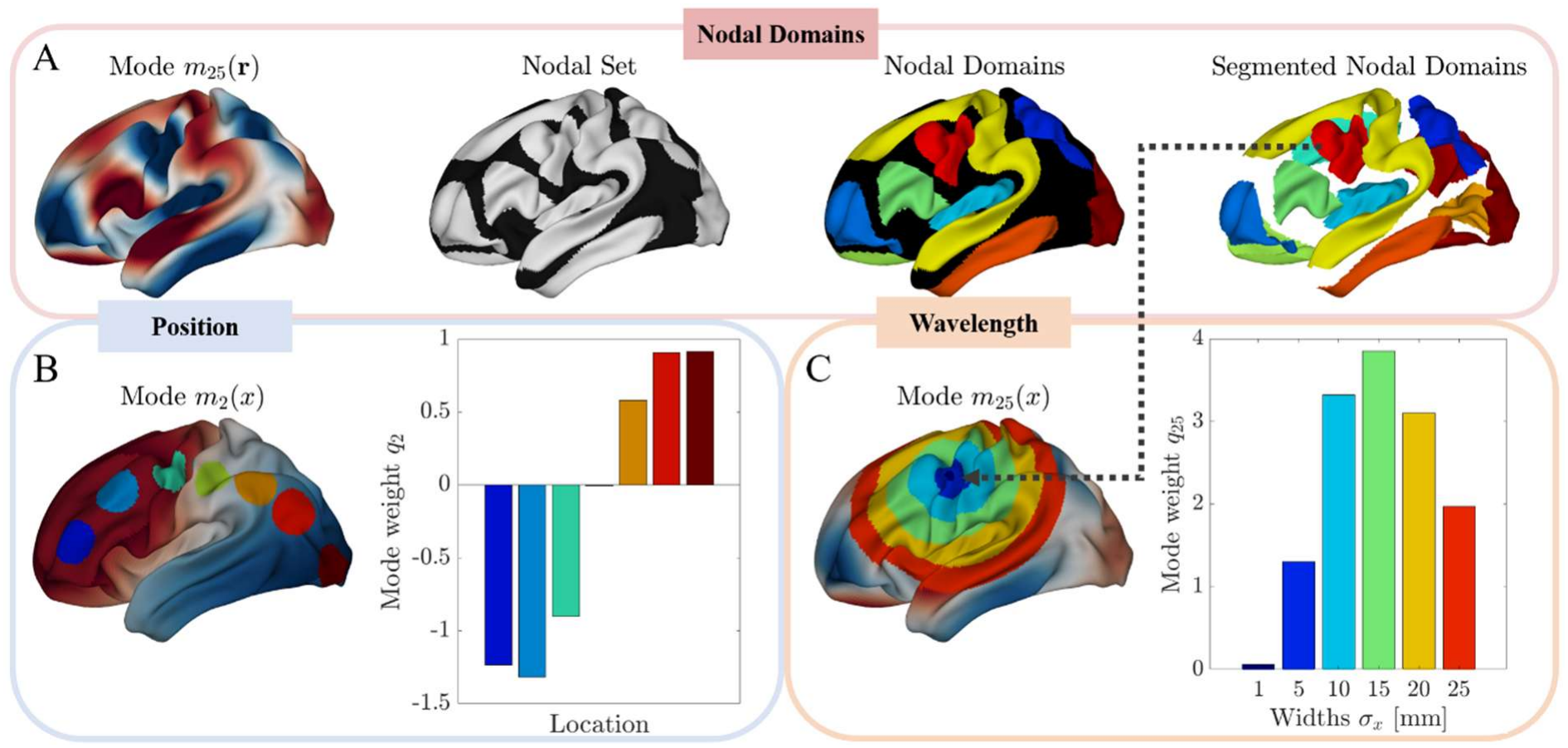
Mode signal depends on the stimulus location and wavelength with respect to nodal domains. **A.** Position and wavelength effects are explained by the nodal domains of the mode. The spatial topography of mode 25 is used to find the nodal set (zero-amplitude regions). The nodal domains are the distinct regions (unique colours) separated by the nodal set. **B**. *Left:* The location of seven arbitrary circular TMS stimuli on mode 2. *Right:* The mode amplitude excited by each of the stimuli (colour-matched), where the stimulus near the nodal line had the smallest amplitude. **C**. *Left:* The location of six arbitrary circular stimuli of different widths targeting a nodal domain of mode 25 (see panel **A** for spatial topography). *Right:* Mode amplitude following each stimulus (colour-matched). Signal is theoretically maximised when the entire TMS stimulus falls entirely within a nodal domain (dotted line showing target domain from mode 25 in **A**).

We identified the most- and least-responsive of the first 75 modes in each location and divided them into their nodal domains (see Methods and Fig. 4**A**). We then projected the stimulation map (empirically, the initial peak of global activity; in simulations, the Gaussian pulse) onto these cortical nodal domains (Fig. 5**A, B**). As predicted, we observed that the most-responsive modes to focal TMS are typically those that capture the bulk of the stimulation signal in a single domain (Fig. 5**A**, “highest” panels contain the majority of the stimulus in a single domain). Conversely, the least-excited mode can be explained by signal split across multiple domains (e.g., parietal *m*_63_(***r***)) or overlapping with the nodal set (e.g., frontal *m*_61_(***r***)) (Fig. 5**A**, “lowest” panels contain signal across domains or on a nodal line). The same effect was observed in the simulations (Fig. 5**B**). Thus, the location and wavelength of the TMS (Fig. 4**B-C**) allow the stimulation of specific sets of modes.

**Figure 5:**
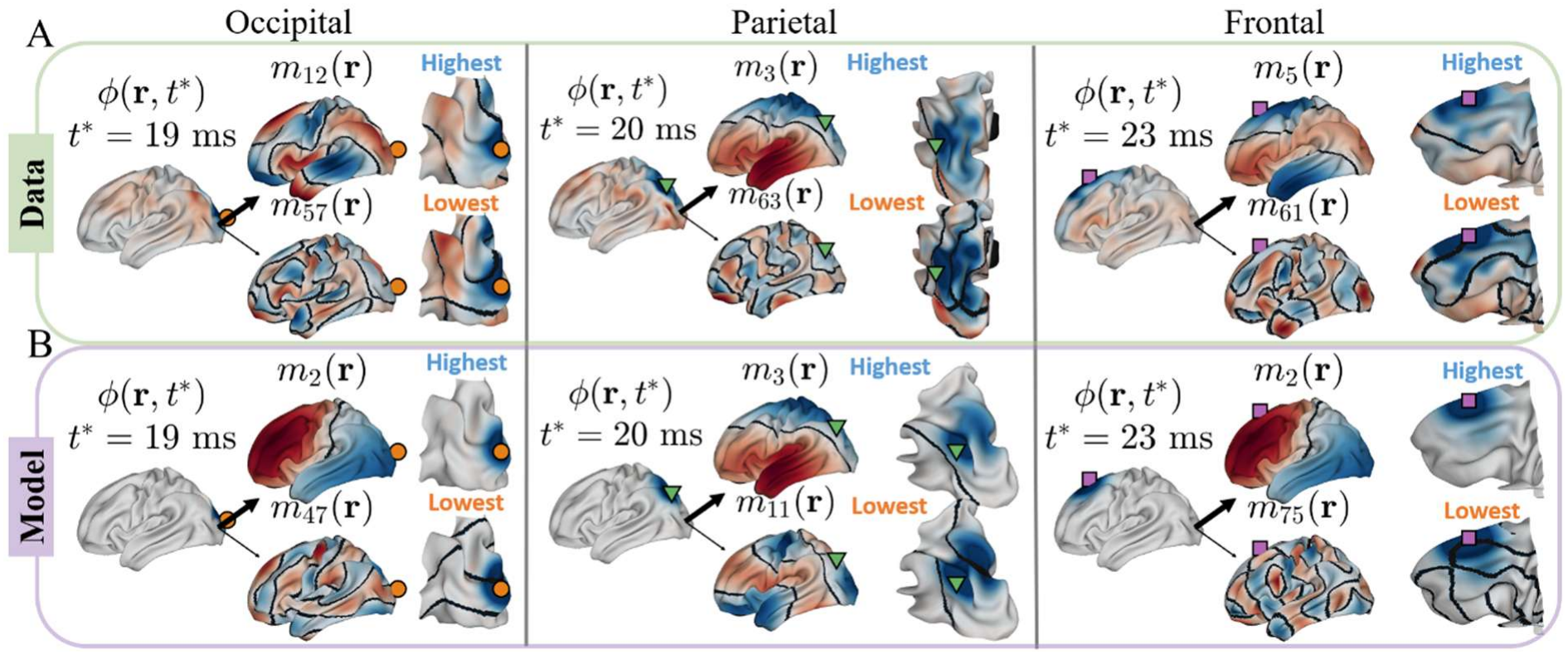
Changes in the activity of specific modes depend on the stimulus shape and location. **A.** Representative illustration showing how TMS-induced changes in the most and least responding modes are explained by the alignment of the mode with the TMS stimulation target. For each cortical target, the leftmost brain shows the activity map at peak time. The middle brains show the most (*upper*) and least (*lower*) responsive modes at *t\** (modes marked with + and ∗ in Fig. 6**A**). The nodal domain (region of low amplitude, see Methods) is shown in black. The brain close-up on the right side of each panel shows the peak activity map overlaid with that mode’s nodal domain, demonstrating that high-energy modes had most of the activity confined by a single nodal domain, and low-energy modes had activity split between domains or centred on a nodal line. **B**. As per panel **A** but for simulations.

**Figure 6:**
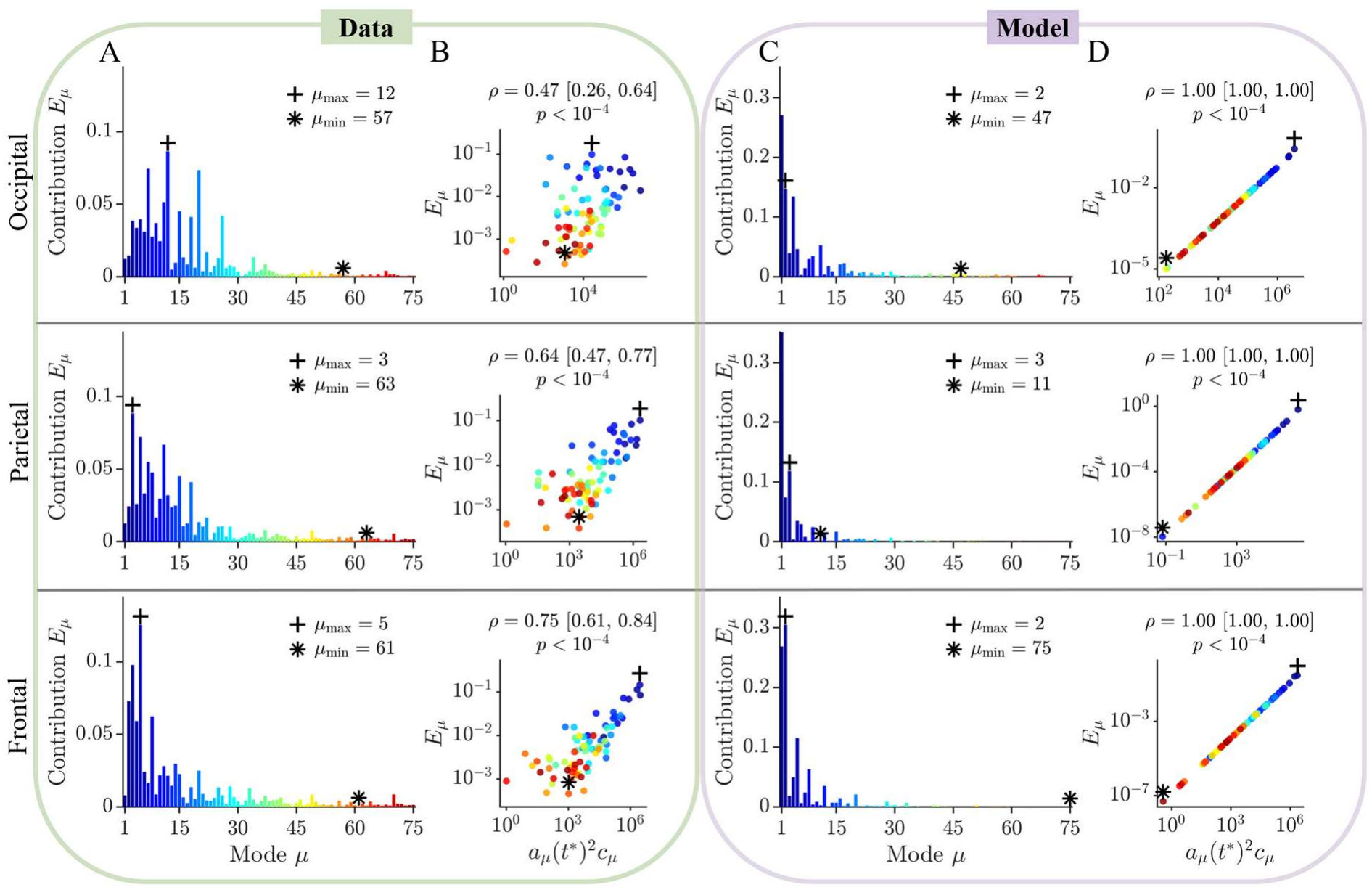
Eigenmodes explain location-specific responses. **A.** Fraction of total signal contributed by each mode in the 250 ms after the first global peak *t*\*. Of the 75 modes shown, those with the highest and lowest signal contribution (*E*_*μ*_) are marked by + and *, respectively. **B**. Relationship between the initial energy injected by TMS into a mode (measured as the amplitude squared at *t*\*) and the total signal in that mode, scaled by an analytically derived correction factor *c*_*μ*_ accounting for eigenvalue 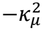 (see Supplementary Material). A high correlation suggests that the energy of the initial conditions (the spatial map during the first global peak in activity) remains in the modes — providing evidence that cortical propagation adheres to wave dynamics. Log-log scale, with colour representing mode number *μ* from 1 (shown in blue) to 75 (shown in red) (same colours as panel **A**). Rank correlation (Spearman’s coefficient *ρ*), 95% Confidence Interval, and p-value are reported for each relationship. **C**. As per panel **A** but for the model results. **D**. As per panel **B** but for the model results.

We tested whether the overlap with the nodal set predicts total mode energy (see Methods). We observed an overall high Spearman’s rank correlation in both data (*ρ* = 0.80 [0.68, 0.88], 0.81 [0.70, 0.89] and 0.80 [0.68, 0.88] in occipital, parietal and frontal, respectively; all p < 10^−17^, n = 75 modes; Supplementary Fig. 4**A**) and simulations (*ρ* = 0.89 [0.81, 0.93], 0.71 [0.55, 0.81] and 0.79 [0.66, 0.87]; all p < 10^−11^; Supplementary Fig. 4**B**). Thus, mode-stimulus alignment, quantified by fraction of signal not overlapping the nodal set, is a strong predictor of mode contribution from initial conditions.

### Eigenmodes evoked during propagation of cortical stimulation applied to different regions

We explored whether this mode-stimulus alignment could explain the unique spatiotemporal response in each cortical location (occipital, parietal, and frontal cortices). We first calculated the signal contribution of each mode to the total activity (Methods) to identify location-specific effects. Results demonstrated that single pulses of TMS excited a higher amplitude in lower eigenvalue modes (Fig. 6**A**), even after accounting for eigenmode grouping (Supplementary Fig. 5**A** *upper*). Of note, stimulation of distinct cortical sites (occipital, parietal, and frontal) excited different modes, a feature also observed in our NFT-based simulations (Fig. 6**C**). Furthermore, the simulations demonstrated an increased dominance of eigenmodes with large spatial patterns (termed long-wavelength modes) explained by the Gaussian pulse width (Supplementary Fig. 6). We demonstrated that the set of excited modes is robust to the different TMS intensities in the dataset (Supplementary Fig. 7**A**), with only a few modest changes in the relative amplitude of excited modes. When comparing the spatiotemporal responses of individual trials, trials with different intensities in the same location had higher average correlation (Supplementary Fig. 7**B**, mean Pearson’s r = 0.91, 0.89 and 0.92 in occipital, parietal and frontal; individual correlations 0.80–0.97; n = 75 modes) than between locations (mean r = 0.63, 0.75 and 0.64; individual correlations 0.41–0.87).

### Total eigenmode contribution compared to initial conditions

In our NFT wave model, inputs to the cortex determine the initial mode amplitudes, which then evolve independently as a linear superposition. This implies that the total signal in each mode is related to the energy injected by a TMS pulse. Thus, the specific signal signatures observed following TMS of the occipital, parietal, and frontal cortices (Fig. 6**A**,**C**) should be predictable from the initial activity of each eigenmode if cortical propagation adheres to wave dynamics. We derived this result analytically (see Supplementary Materials) and determined that a correction factor *c*_*μ*_ is required, which scales mode contributions by eigenvalue. Our results showed that the scaled initial square amplitude in each eigenmode, *c*_*μ*_|*a*_*μ*_ (*t*\*) |^2^, was correlated with the total signal contribution post-TMS (Fig. 6**B**, Spearman rank-correlation *ρ* = 0.47 [0.26, 0.64], p = 1.9 × 10^−5^; *ρ* = 0.64 [0.47, 0.77], p = 4.6 × 10^−10^; *ρ* = 0.75 [0.61, 0.84], p = 9.0 × 10^−15^ for occipital, parietal and frontal; n = 75 modes). As expected, these relationships were replicated in the simulations (Fig. 6**D**, *ρ* = 1.00 [1.00, 1.00], 1.00 [1.00, 1.00] and 1.00 [1.00, 1.00] for occipital, parietal and frontal; all p < 10^−35^, n = 75 modes). Overall, both the eigenvalues and eigenmodes, calculated solely from the geometry of the cortex, related the initial activity to the total activity after spatiotemporal evolution. These results provide evidence that many cortical eigenmodes evolve approximately independently, a hallmark of modes in a separable and linear wave equation.

The eigenvalue correction, to some extent, accounts for the apparent dominance of modes with large spatial wavelengths in the signal, by recognizing that mode amplitude scales inversely with eigenvalue. That is, correcting by eigenvalue increases signal from higher eigenmodes, while decreasing signal from lower eigenmodes. Therefore, the spatial wavelengths involved in TMS would be more readily observed in the corrected distribution. To assess the wavelength content, we grouped the modes by their approximate spatial wavelength (using spherical harmonic eigengroups) and compared the energy contribution from each group to the cortical response (Supplementary Fig. 5**A-B**). Before the correction factor, we observed a dominance in contributions from the first eigengroups, as expected from their lower eigenvalue (Supplementary Fig. 5**A-B** *upper*). However, after the correction factor, the distributions were more evenly spread between eigengroups (Supplementary Fig. 5**A-B** *lower*). Therefore, the initial conditions after correction (Fig. 6**B**,**D**) can be interpreted as the contribution to the signal irrespective of wavelength.

### Specificity of initial conditions to predict total energy

We created null models to discern if the prediction of total mode energy from initial conditions (Fig. 6**B**,**D**) was driven by the specific pattern in each location and not shared properties of TMS in general (i.e., the data is not better explained by a TMS-pulse of similar spatial wavelength applied elsewhere). We performed cross-condition predictions where the initial conditions from one location was paired with the total energy from each other location (Supplementary Fig. 8). In the model, the congruent pairings emerged as the strongest prediction of total energy, while incongruent pairings had a maximum Spearman’s correlation of *ρ* = 0.5 [0.29, 0.66] (p = 5.0 × 10^−6^; Supplementary Fig. 8**B**). However, in the empirical results (Supplementary Fig. 8**A**), only the frontal stimulation demonstrated that congruent initial conditions were the strongest predictor. The occipital total energy was more strongly correlated to the parietal and frontal initial conditions (*ρ* = 0.77 [0.64, 0.86] and 0.66 [0.49, 0.78], respectively, vs. 0.47 [0.26, 0.64] in the congruent condition), and parietal total energy more strongly correlated to the frontal initial conditions (*ρ* = 0.67 [0.51, 0.79] vs. 0.64 [0.47, 0.77] in the congruent condition). This demonstrates that different initial conditions can predict response, and uniquely predicting initial conditions based on spatiotemporal response (the inverse problem) may not be possible.

We further assessed the ability for non-specific initial conditions with comparable spatial wavelengths to predict the total evolution. For the initial conditions in each location, we generated spatial-autocorrelation preserving (SAP) nulls via eigenstrapping^23^ yielding N=1,000 alternative spatial maps. Then, we calculated the rankwise correlation of these null maps to the total energy in each location and reported the percentile of correlations that were stronger than the genuine initial condition. We found that initial conditions unrelated to TMS stimulation, but preserving similar spatial wavelengths, yielded stronger correlations to observed responses than the genuine initial conditions frequently for the occipital total energy (698 of 1,000 null maps; genuine *ρ* = 0.47 [0.26, 0.64] vs. null 0.51 ± 0.08, mean ± SD; p = 0.698), sometimes for the parietal condition (103 of 1,000; *ρ* = 0.64 [0.47, 0.77] vs. null 0.55 ± 0.08; p = 0.103), but not for the frontal condition (0 of 1,000; *ρ* = 0.75 [0.61, 0.84] vs. null 0.52 ± 0.08; p < 0.001) (Supplementary Fig. 9**A**). Whereas in the model, genuine initial conditions were always the strongest observed (0 of 1,000 null maps at each site; *ρ* = 1.00 vs. null means of 0.35–0.44; p < 0.001) (Supplementary Fig. 9**B**). Overall, this demonstrates that the spatial wavelength of initial conditions plays a large role in the resulting total energy and may obscure the role of stimulation location itself in predicting the total energy. Furthermore, the TMS-artefact affecting the first 8 ms of EEG signal may obscure the specific initial conditions.

### Signal reconstruction using spatial modes and temporal damped waves

Having established that modes relate brain structure to observed cortical response, we next investigated whether the temporal aspects of NFT can provide further insights. NFT predicts that each mode responds as a sum of damped waves, dominated by a few eigenfrequencies^24,25^. These eigenfrequencies correspond to the eigenvalues of each mode and follow a dispersion relation. In general, higher temporal frequencies are associated with higher spatial frequencies. This principle is ubiquitous in wave equations, and if this mode-frequency relationship is observed, it could allow the full TMS-induced spatiotemporal response of the cortex to be predicted from initial conditions. Furthermore, these eigenfrequencies and modes would allow for a compact and tractable representation of neural activity in space and time.

To explore these mode-frequency relationships, we used a spatiotemporal decomposition. This approach allowed us to assess the existence of single-frequency damped waves in each mode. We started by creating a “dictionary” of spatial eigenmodes paired with damped waves, with each unique pairing called an “atom” of the signal. These atoms were fitted to the data via Orthogonal Matching Pursuit^26,27^ (OMP) (Supplementary Fig. 10, Methods), yielding a weight for each atom that represents its contribution to the data.

We applied OMP to the empirical and simulated cortical responses, and found that with 225 atoms, damped waves and eigenmodes represent most of the signal (percentage of energy explained > 91% for both, Fig. 7**A-B**). To assess the specificity of damped waves and modes to cortical propagation, we compared this performance with the performance on surrogate data constructed by shuffling the spatiotemporal evolution in time, and space (including with eigenstrapping^23^ to preserve spatial autocorrelation). These surrogates assess whether this accurate and compact decomposition can be interpreted as a genuine alignment of field-theory predicted spatial and temporal signatures in the data, or if these chosen signatures are somehow efficient independent of the generating system. For the simulations, contrary to expectations for ideal wave propagation, OMP performance was highest for the naïve spatial shuffle (Fig. 7**B**). However, the spatial shuffle created small wavelength patterns not captured in the first 75 modes, and therefore less signal for the OMP to fit. Thus, the increase in performance is indicative of less overall signal instead of an improved ability to explain random activity with wave dynamics. Excluding these surrogates, the OMP performance on simulations was highest for the unshuffled signals. In the empirical data, the OMP performance was typically highest for the genuine data; however, surrogates that preserved spatial autocorrelation and temporal continuity had similar performance (Fig. 7**A**). That is, the mode-wave dictionary was specific to the data but is also a convenient basis set for decomposition whenever space and time structure remains. To unpack whether the cortical signals were explained, and not just decomposed, by the model, we explored whether the detected frequencies, and mode-frequency pairings adhered to wave principles.

**Figure 7:**
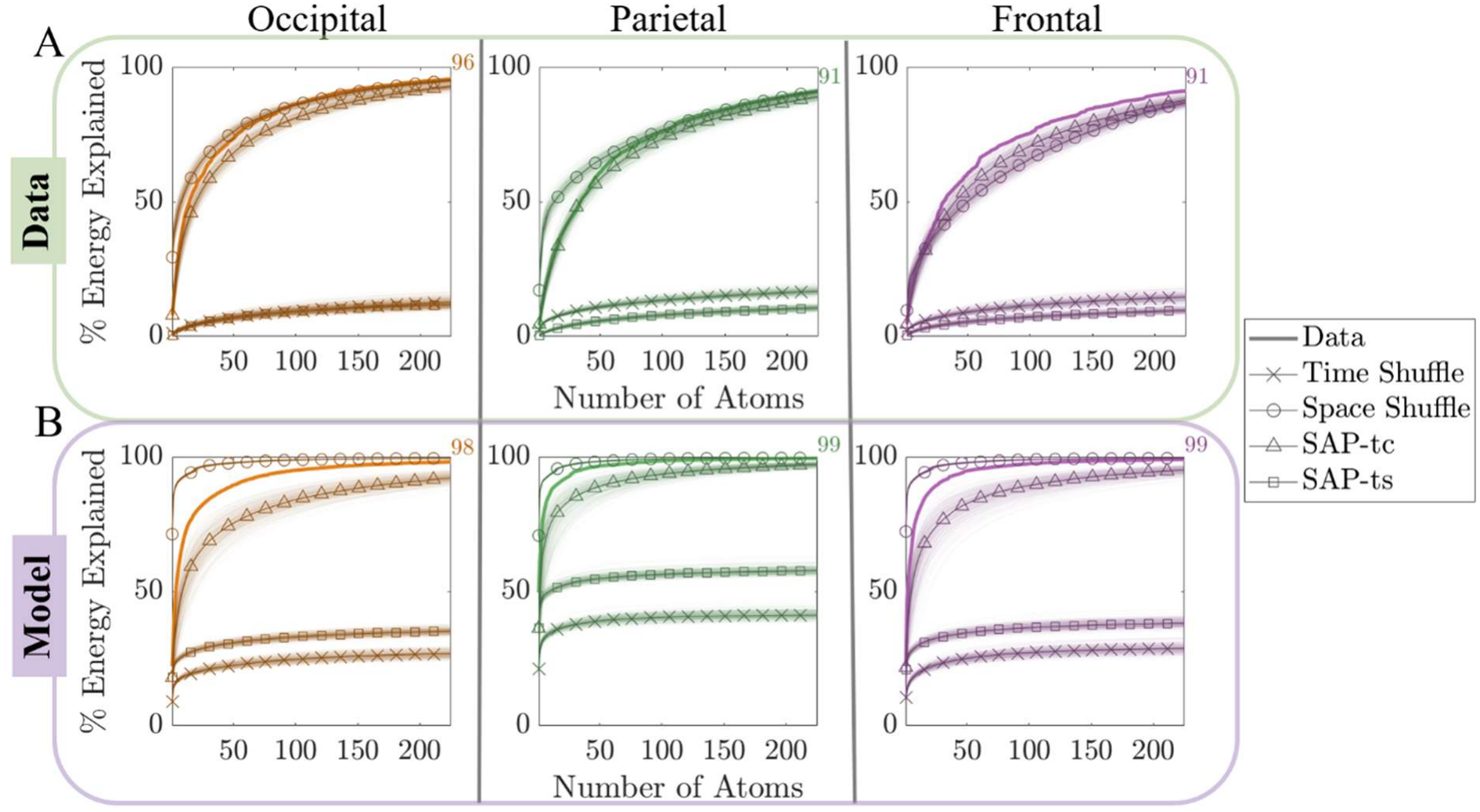
Reconstruction accuracy as a function of the number of OMP atoms for data, model, and surrogates. **A.** Percentage of the total energy in the spatio-temporal data reconstructed by the OMP method depending on the number of atoms used. Results for each location are shown by colour, with results from applying OMP to the data after temporal shuffles (n=250), spatial (n=250) shuffles, spatial-autocorrelation preserving shuffle (SAP) with temporal continuity (SAP-tc, using eigenstrapping) (n=250), and SAP temporally shuffled continuity (SAP-ts) (n=250). These shuffles provide a comparison for OMP applied to non-biological signals (cross, circle, triangle, square lines, individual traces shown; see Methods). **B**. Percentage of total energy explained for simulations.

### Mode-frequency relationship and location-specific frequencies

OMP decomposition revealed distinct temporal frequency profiles in the empirical data (Fig. 8**A**, *upper*), which were absent in the model (Fig. 8**B**, *upper*). In the overall temporal frequency response across all modes, the model and the data demonstrated an overall strong response around 8-10 Hz (5-10 % of total signal) and a weaker response in high-frequency signals. However, the empirical data also contained additional temporal frequency peaks not observed in the model. Notably, these additional temporal frequencies were unique to each stimulation location. The occipital response was dominated by <12 Hz neural activity, the parietal response demonstrated a strong 20 Hz signal, and the frontal stimulation a 24-28 Hz response. We further confirmed this location-specific effect by marking the highest-weighted atom measured by OMP (Fig. 8**A-B**, coloured lines). In the empirical data, the strongest spatial mode and temporal frequency pairs were distinct in each location (pairs [mode number, temporal frequency]: [12, 8 Hz] occipital, [11, 20 Hz] parietal, [5, 24 Hz] frontal). These mode numbers matched the highest-energy modes from Fig. 6**A** (except the parietal location where *μ* = 11 was the second highest), and their peak temporal response frequencies (8 Hz occipital, 20 Hz parietal, 24 Hz frontal) align with the observations in the original dataset^21^ of location-specific frequencies in these particular regions (8 Hz occipital, 19 Hz parietal, 29 Hz frontal). The model pairings also recapitulated the highest-responding modes from Fig. 6**C**. However, critically, their temporal frequencies were independent of the stimulation location.

**Figure 8:**
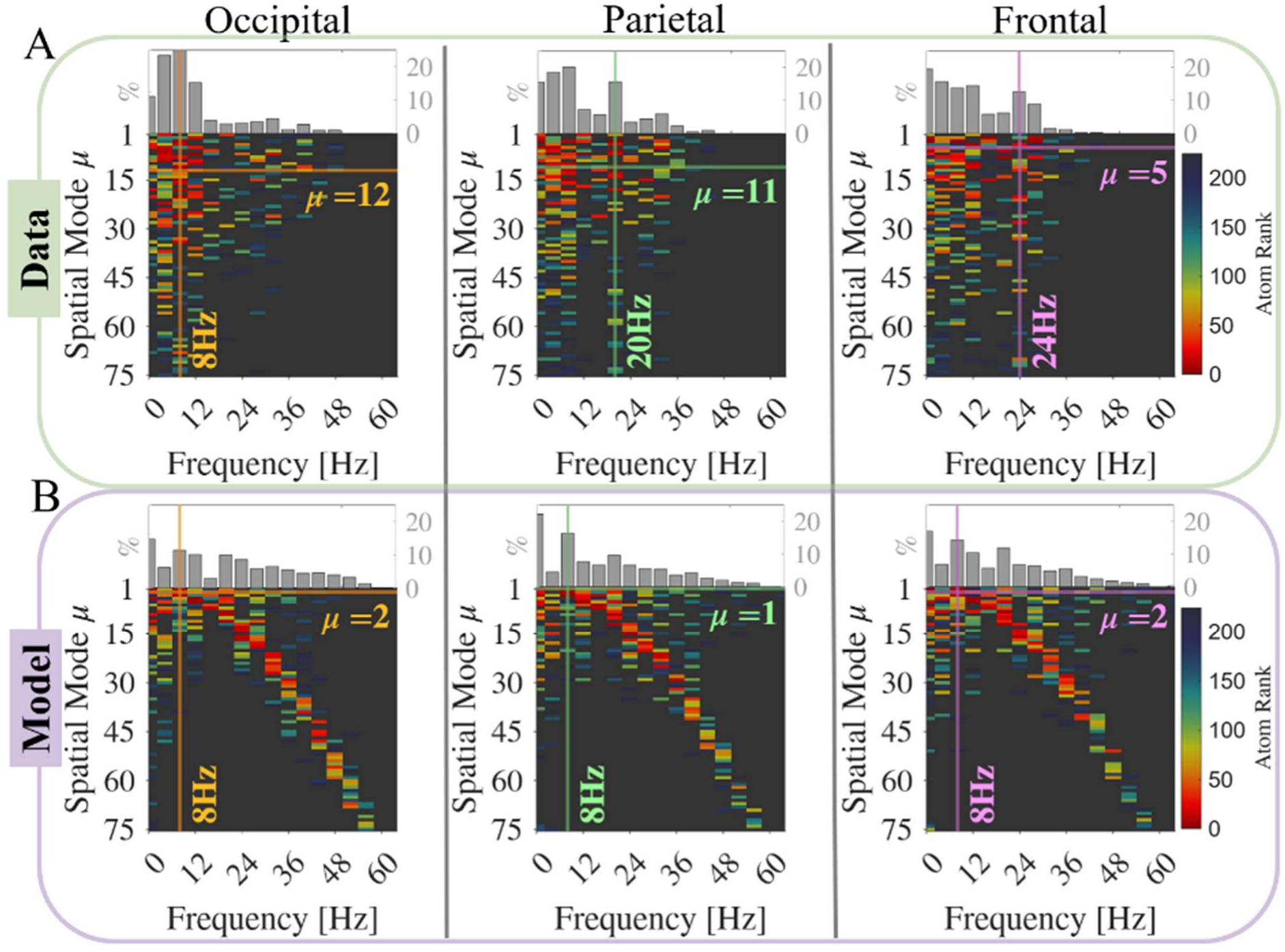
Empirical mode-frequency response includes location-specific effects, violating expected wave dynamics. **A.** Empirical OMP results from decomposing 250 ms of TMS-induced cortical responses after the first global peak *t*\* (Methods). *Upper (light grey bars)*: The total weight (sum of *w*) in the damped waves of different frequencies fit to the empirical data. This is the sum of all atom weights at a given frequency, reflecting total frequency content. *Lower:* Atom rank (lower value indicates mode explaining more of the data) for each mode-frequency pair. The coloured lines show the highest-weighted atom (rank 1), excluding the first mode. **B**. Model OMP results from decomposing 250 ms of simulated propagation after local delivery of the TMS pulse.

The empirical data demonstrated no relationship between mode and peak frequency (Fig. 8**A**, *lower*), where Spearman’s correlation between mode number *μ* and the highest weighted frequency of that mode was not statistically significant (Supplementary Fig. 11**A**; Spearman’s *ρ* = −0.05 [−0.29, 0.19], p = 0.68; *ρ* = −0.08 [−0.33, 0.18], p = 0.56; *ρ* = 0.12 [−0.15, 0.37], p = 0.38 for occipital, parietal and frontal; n = 68, 59 and 56 modes). Conversely, in the model, the higher spatial modes were linked with higher temporal frequencies (Fig. 8**B**, *lower*), reflecting a dispersion relation (Supplementary Fig. 11**B**; *ρ* = 1.00 [0.99, 1.00] at all three sites, all p < 10^−60^; n = 66, 60 and 59 modes). Each spatial mode in the *in silico* results responded with a clear dominant temporal frequency, which was consistent irrespective of stimulation location (e.g., for mode 2, the highest responding temporal frequency was 8 Hz in all three locations). In contrast, results from empirical data exhibited location-dependent temporal frequencies and spatial modes that violate the expected dispersion relation (higher temporal frequency with higher spatial modes). These findings demonstrate a key feature of the cortical response to brain stimulation that is not explained by geometric propagation and this NFT model. In the model, temporal frequency content is governed by the spatial wavelength of the stimulus (determining the modes, Supplementary Fig. 6) and the mode-frequency relationship (Fig. 8**B**). Therefore, NFT predicts a similar frequency response from all locations for TMS pulses of similar spatial profile. The only expected differences occur from how the stimulation location is aligned with the nodal set of particular modes, which causes only modest temporal frequency changes^28^. In contrast, the empirical results showed that modes of the same spatial wavelength respond to TMS with location-specific temporal frequencies.

We note that while the model included a single value for cortico-thalamic feedback delay (*τ* = 85 ms), changing this value globally is not sufficient to introduce violations in the mode-frequency relationship such that higher spatial modes respond with lower frequencies.

### Temporal evolution of individual mode amplitudes

Our NFT model predicts that, following a perturbation, each mode responds with a damped wave that decays in amplitude after the initial peak (Fig. 1**C**). Therefore, we expect that most of the energy contributions from each mode will be in the initial stages of response. We observed that the empirical data (Fig. 9**A**,**B**) violated these model predictions (Fig. 9**C**,**D**).

**Figure 9:**
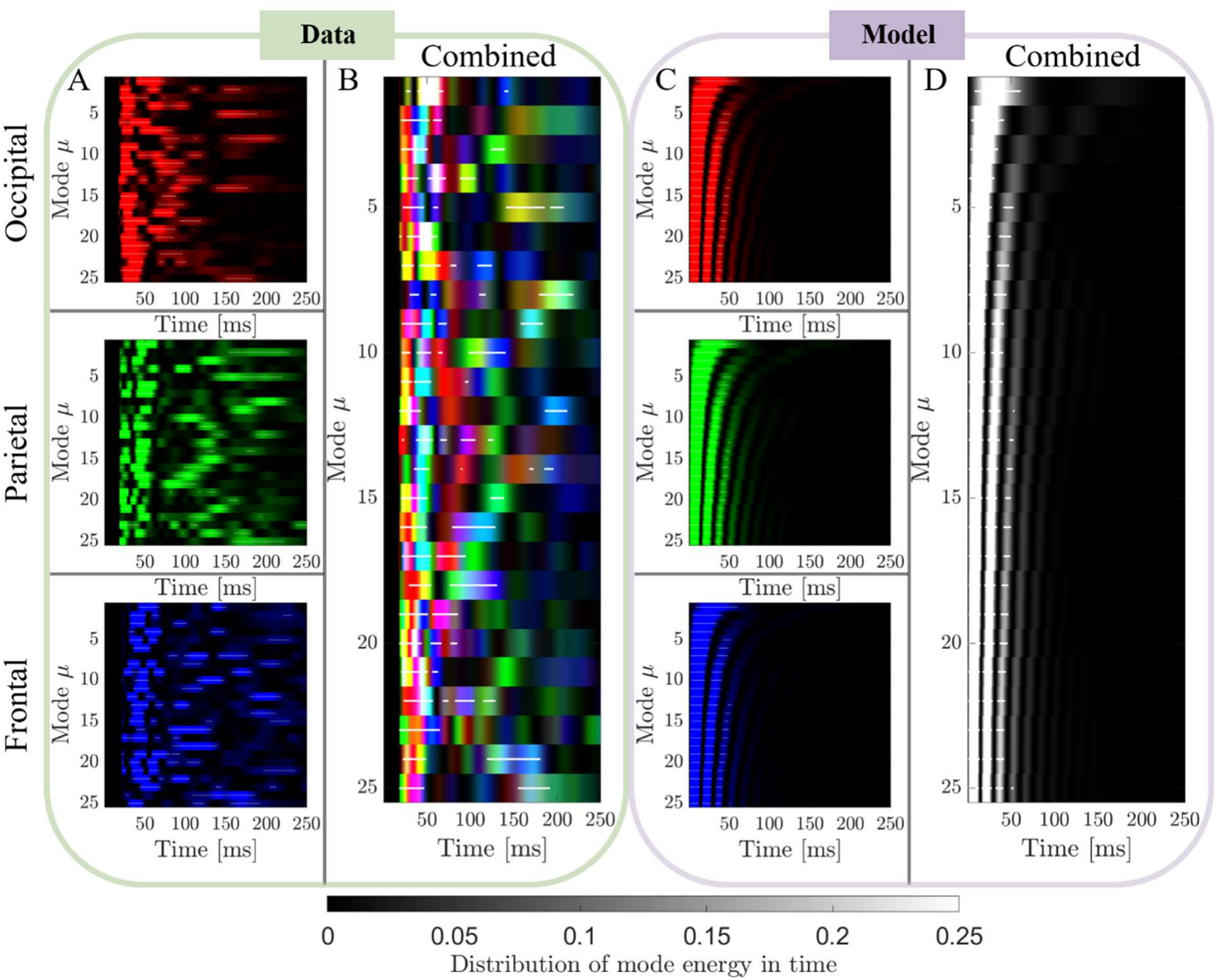
Temporal mode responses. **A.** Distribution of energy in time within each mode (fraction of total mode energy introduced at that timestep) for the first 25 modes in the three locations. Colour intensity reflects that a mode had higher activity during those times. **B**. Combined energy increases for the three locations. Each location maintains the colours from panel **A** (red, occipital; green, parietal; blue, frontal), such that combinations can be observed (white = all; cyan, magenta, orange, two-location mixes). Time points where more than 7.5% of total energy was introduced on average in the three locations are marked by white dots. **C**. As per panel **A** but for the model results. **D**. As per panel **B** but for the model results.

The model exhibited the largest energy increase in mode energy during the first oscillation of each mode, with decreasing amplitudes and negligible contributions after ∼75 ms (Fig. 9**C**). These contributions were all exactly in phase across the three locations, demonstrating clear stimulus-independent mode behaviour (Fig. 9**D**). Conversely, in the empirical results, energy increased across modes at different times (Fig. 9**A**), and with unique signatures depending on the stimulus location (Fig. 9**B**). We categorised three different “energy behaviours” in the data. *Universal energy increase*: Some modes increased in energy across all three locations with similar timing (bright and white sections in Fig. 9**B**), e.g., modes 4,6,13,22 around 45-60 ms, modes 10,16,18 around 75-125 ms, and modes 5, 8, 25 around 150-200 ms. The alignment of timings suggests a shared global process, while the specific modes may emerge due to the shape and location of the process e.g. somatosensory inputs. *Timed energy increase:* Other mode violations occurred in the same mode, but at different times across stimulation locations (e.g., mode 15 at 66 ms post-stimulation for occipital TMS response, 110 ms parietal TMS response, and 190 ms for frontal TMS response). These mode violations suggest location-specific differences in timing which may link to factors like cortico-thalamic feedback or non-geometric propagation via long-range connections. *Idiosyncratic energy increase*: Most observed violations did not demonstrate clear timing or comparable features across locations (primary colours in Fig. 9**B**). These modes, instead, exhibited energy increases throughout the response.

Altogether, these differences in mode energy increase are directly responsible for violations in the prediction from initial conditions (Fig. 6**B**), because the prediction relies upon the scaled mode contributions at *t*\* maintaining relative strength through to 250 ms. Therefore, when modes increase in energy later, they overtake the initially excited modes (e.g., mode 8 has meagre contributions to the initial occipital and parietal response, but the timed energy increase at ∼150 ms provides a significant response). Thus, while damped oscillations capture much of the overall response to stimulation, the full spatiotemporal responses are more complex than is easily explained by relatively simple neural fields.

## Discussion

We examined the propagation of stimulation-evoked neural activity (EEG responses to TMS) across the cortex through the lens of cortical eigenmodes with spatiotemporal dynamics governed by NFT. This framework enabled a direct test of whether cortex-wide responses to local perturbations conform to predictions of damped wave propagation constrained by cortical geometry. Our results reveal a dissociation between spatial and temporal predictions: while aspects of the spatial structure of the responses are consistent with eigenmodes and eigenvalues derived from cortical geometry, their frequency content and temporal evolution depart from model expectations. By identifying both the successes and limitations of a geometry-based wave description, this study advances understanding of the principles governing the propagation of large-scale neural dynamics. Such knowledge is essential for explaining brain function, understanding adaptive reorganisation following focal cortical inputs, as well as the widespread functional consequences of focal brain lesions^20^, and developing neuromodulation strategies intended to affect brain areas beyond the stimulation site.

### Geometric contributions

Cortical geometry explained a substantial fraction of the stimulation-induced change in signal energy across eigenmodes based on the initial conditions. The NFT framework provides a mechanistic account of this mode selectivity: modes are preferentially recruited when the spatial profile of the stimulation overlaps constructively with their cortical topology, whereas stimulation spanning opposing nodal domains leads to cancellation. We demonstrated that “mode-stimulus alignment” can be used to predict elicited modes. This principle could have clinical applications. Individualised TMS targeting could be optimised not only based on anatomical or functional landmarks, but also by aligning the spatial profile of the induced electric field with the nodal topology of patient-specific eigenmodes implicated in a given disorder, thereby selectively engaging — or avoiding — distributed cortical patterns relevant to symptoms or treatment response.

Beyond spatial predictions, the spatiotemporal activity was well described by the NFT-derived eigenmode and damped-wave basis set, compressing high-dimensional EEG data (60 electrodes, 250 time-points) into 225 pairings with 91% of activity explained. The high reconstruction accuracy of the EEG data with damped-wave eigenmodes alone motivates the use of cortical eigenmodes as an efficient, low-dimensional basis for representing stimulation-evoked EEG dynamics^29^, analogous to recent applications in resting-state fMRI^19^.

Overall, these observations suggest that a linear wave-equation provides predictive power for macroscopic cortical propagation. Beyond the parsimonious decomposition of activity from cortical geometry, we observed that propagation adheres to wave principles. The shape of the cortex provides eigenmodes with eigenvalues that together predict how signals will evolve from initial conditions. While this study involved causal perturbations via TMS to elicit specific initial conditions, the principle may be general to all cortical activity, regardless of source. It predicts that sensory information drives new waves that superimpose with current activity and propagate together through the brain. Furthermore, cortical geometry alone may provide substantial predictive power regarding cortex-wide responses, although additional information about connectivity and local neuronal dynamics may be required to more accurately account for their spatiotemporal evolution.

### Non-geometric contributions

At the same time, several prominent features of the empirical data were not captured by the model. Whereas NFT predicts stimulation-invariant frequency responses governed by a fixed dispersion relation, the data exhibited distinct frequency profiles for frontal, parietal, and occipital stimulation. While small changes in frequency response can be observed when stimulating a physical object in different locations (e.g. a drum, see Fig. 4.18 of Wagner 2006^28^), and the different resting-state alpha rhythms may be explained by overlapping modes^16^, the large (approximately three-fold) difference in response frequency observed here is unexpected in a translationally invariant wave equation. Other works explained these location-specific frequencies with a 3-node neural mass model with location-specific cortico-cortical connectivity and local dynamics^30^. While this approach fitted the time-series of 3 individual regions rather than the whole-cortex spatiotemporal response, it motivates the application of a similar spatial heterogeneity in whole-cortex NFT models^31^.

Further deviations from model predictions were evident in the temporal evolution of mode energies. The data exhibited stimulus-specific and often aperiodic increases in mode energy (*idiosyncratic energy increase*), whereas the model produced simpler mode activity consistent across stimulation sites. Mode interactions arising from nonlinearities may account for energy exchange between modes, while global, time-locked increases in energy across stimulation sites (*universal energy increase*) may reflect additional sources of cortical input. Lastly, modes that were consistently excited but with stimulation-location-specific timing (*timed energy increase*) may reflect heterogeneous cortico-thalamic interactions or contributions from regions with non-geometric responses that respond when the TMS signal arrives.

Additionally, while our predictions of mode activations from initial conditions were statistically significant, we observed that eigenmode response to occipital and parietal stimulation were better explained by alternative initial conditions, whereas frontal predictions were specific to frontal stimulation. This asymmetry is consistent with the universal energy increase described above: if late-arriving, non-specific input is similar to the frontal initial condition, frontal-derived predictions would carry information relevant to all three sites, while occipital and parietal initial conditions would lack this shared component and appear less self-predictive by comparison. Two alternative explanations remain possible: the assumption of homogeneous geometric propagation may simply hold more accurately for frontal cortex, or the fitted initial condition may not fully capture the delivered TMS pulse at all sites — the latter cannot be resolved with the current TMS-EEG data, since the first 8 ms of response are lost. Together with the energy behaviours above, this result reinforces that deviations from independent, linear mode evolution not only distort response timing and frequency but also weaken the spatial predictions that otherwise hold.

### Future directions

The deviations in model behaviour motivate tailored improvements to the linear NFT model. We anticipate several anatomical and dynamical features may explain these deviations and can be incorporated in future models. These extensions may provide specific explanations for the different divergences of empirical data from the NFT model. (i) Including NFT neural population non-linearity^14^, feedback-modulated gains^32^, and sub-cortical structures^33^ may explain the lack of a dispersion relation and idiosyncratic energy increases. However, a translationally invariant model is unlikely to predict the site-specific frequency differences. (ii) Spatially heterogeneous cortico-thalamic interactions^34,35^ are a candidate for the site-specific frequencies, since they drive the dominant spectral response in NFT^36^, and are consistent with recent evidence^35^ suggesting that both cortico-thalamic and cortico-cortical interactions drive location-specific differences in the initial 10-50 ms post-TMS. Additionally, (iii) spatially heterogeneous cortico-cortical connectivity^37–40^, and propagation speed^31^ may drive location-specific rhythms, and cortico-cortical loops are implicated in late (>100 ms) TMS response^7,41^. While maintaining the linear system of equations, these alternative eigenmodes may be connectome-dominant^42,43^ or geometry-dominant with connectome perturbations^38–40^, and could be benchmarked by testing their ability to explain spatiotemporal responses (e.g., decreased idiosyncratic energy increase due to reduced mode-mode interactions). However, if this is not sufficient, (iv) including realistic distributions of cortico-cortical conduction delays^44^ via integrodifferential models^45–47^ is a possibility, but these models do not necessarily reduce to wave equations (PDEs) and become more complex to simulate and analyse.

While the observed idiosyncratic energy increase may be explained by alternative eigenmodes, and timed energy increases by spatially heterogeneous propagation and delay, the universal energy increases shared by all TMS responses remain unexplained. Possible explanations include (v) modelling more precise cortical inputs to reflect TMS temporal structure (e.g. pulse duration, angle, phase) and additional indirect inputs (e.g. physiological, sensory, cognitive). The spatial topography of the modes undergoing the universal energy increases, and the timing of their violation, may suggest underlying causes. Furthermore, other temporal deviations may be resolved by (vi) modelling trial-specific initial conditions and including spontaneously driven model activity to explore the role of TMS timing and eigenmode phase^48,49^, and (vii) creating subject-specific analysis with individualised eigenmodes to explore additional variance.

By better accounting for the interplay between geometric and non-geometric factors, these model extensions may improve our understanding of large-scale neural dynamics in the healthy brain^6,39,40^ and help explain how local alterations in neuronal dynamics following focal brain lesions affect activity in distant cortical regions^20,50^.

### Limitations

The data and approach include several limitations. Notably, our analysis focused on grand-averaged responses to isolate evoked activity, whereas trial-specific initial conditions could capture variability in single-trial dynamics. Furthermore, we used the same model for all participants, collapsing inter-individual variability in cortical geometry, conduction parameters, and corticothalamic dynamics. While a high number of stimulations were used in the averages, the limited number of participants (n=6), and high within-subject similarity (Supplementary Fig. 12) motivate replication in separate datasets with a subject-level approach.

Lastly, possible artefacts in TMS-evoked scalp-based EEG represent an important limitation. Multiple factors, including stimulation site^21^, endogenous brain activity^48^, and stimulus intensity^49^, shape TMS responses. Recent work has demonstrated that even with auditory masking, TMS-associated sounds can elicit EEG responses between 60 and 300 ms post-stimulation^51^, leading to correlated spatial patterns across stimulation sites. However, our dataset was free from these correlations in the first 110 ms of response (Supplementary Fig. 13), and subjects did not report perceiving the coil discharge due to effective masking noise. Therefore, model deviations cannot be largely attributed to auditory contamination. Nevertheless, alternative stimulation paradigms, such as those using direct electrical stimulation with intracranial electrodes^5^, are important for replicating and extending these findings. Furthermore, the adopted NFT model assumes a physiological regime with linear dynamics, while TMS introduces a larger-than-physiological input. Therefore, replication with spatially localised sensory-evoked data may enable tests well within the physiological regime.

### Conclusion

We assessed the extent to which cortical geometry constrains whole-brain responses to local neural perturbations using a well-studied neural field model. We found that while geometry accounts for a substantial portion of the spatial structure of stimulation-evoked activity, it fails to fully explain the observed temporal and spectral dynamics. Critically, this failure was invisible to spatial analysis alone: cortical eigenmodes, tested only against time-averaged or spatial predictions, would have appeared sufficient. The model deviations emerged by comparing temporal dynamics to NFT predictions, and they point to likely roles for inhomogeneities in the cortex and/or its connectivity. These findings clarify the role and limits of geometry in shaping evoked brain dynamics and provide important constraints for future theories of large-scale neural organisation in health and disease. Such models may inform the design of therapeutic neuromodulation strategies and help explain the widespread functional consequences of focal brain lesions. We suggest that cortex-wide models of brain dynamics benefit from causal elicitation of spatiotemporal activity to test their predictions, revealing departures from theory, and motivating future improvements.

## Materials and methods

### TMS-EEG dataset

We used simultaneous TMS-EEG data from Rosanova et al., 2009^21^. A detailed description of the data is provided in the Supplementary Information. The 60-channel EEG data were source reconstructed into a 3004 vertex space, then projected onto a 64k vertex cortical surface (both 32k hemispheres from the fs-LR 32k surface template). EEG was down-sampled to 1000 Hz, and we extracted TMS response as the 300 ms time-series after stimulation, excluding the first 8 ms from analysis due to TMS artefact^21^. Each participant (n = 6) had TMS applied to three different sites (occipital, parietal, and frontal), and with different stimulation intensities. We took these data as the activity field on the cortex *ϕ*_*j*_(***r***, *t*) (for single trial *j* at every location ***r***, and time t).

### Grand average cortical propagation

We constructed a grand-average cortical response from the thousands of individual TMS pulses given to each location (n = 2314 occipital, 2396 parietal, 1536 frontal), aggregating responses across participants and stimulation intensities. Averages were constructed by summing single-trial activity fields 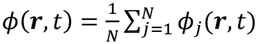 from the same stimulation location.

We observed that the cortex-wide TMS-evoked responses from stimulations applied to the same location were more strongly correlated (albeit weakly) across participants (two-sample t-tests: mean trial-to-trial correlation within a site 0.045–0.085 vs. between sites 0.010–0.037; mean differences 0.018–0.075, each with a 95% CI narrower than ±0.0003; Cohen’s d = 0.20–0.77; all p < 10^−15^; correlations computed between all pairs of the 1,536–2,396 trials per site); Supplementary Fig. 12**C**). This reflects that while TMS induces a local response, overall there were similarities between cortex-wide activity in these trials, justifying the calculation of grand averages to improve signal-to-noise. The three grand-average time series exhibited distinct dynamics (Supplementary Fig. 13), with no strong evidence for contamination by sensory artefacts (a common concern in the field^51^). That is, the grand-average responses capture the global integration of locally stimulated signals originating from different locations.

### TMS pulse

For simulated TMS responses, we required a TMS pulse model. Thus, to align the spatial properties (location and wavelength) of this model with the empirical TMS pulses, we fitted a Gaussian to the spatial map at the time corresponding the first local extremum of the global (summed) signal more than 10 ms after the pulse for each stimulation site: *t*\* = 19 ms (occipital), 20 ms (parietal), and 23 ms (frontal) (Supplementary Fig. 1). The Gaussian kernel was defined by 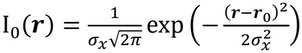, with two free parameters: ***r***_0_ representing the location in 3D space and *σ*_*x*_ representing the spatial scale. This fitting was performed in MATLAB using the function *fminsearch*, maximizing the correlation of the Gaussian kernel I_0_(***r***) to the peak time map *ϕ*(***r***, *t*\*), and constraining the maximum distance from the TMS origin ***r***_0_ to the cortex as less than 25 mm (min(|***r***_mesh_ − ***r***_0_|) < 25 mm). The TMS pulse delivers energy in ∼280 μs (faster than typically studied EEG frequencies)^21^; thus, we modelled the pulse as an impulse function at a single time point.

### NFT simulations

To simulate cortical activity, we adapted the NFT Robinson model implemented by Pang et al., 2023^19^, with a linear thalamic term reminiscent of the compact model from Kim and Robinson, 2007^22^. A detailed description of the simulation and theory is given in the Supplementary Information. By adding thalamic feedback and approximating the stimulation as an impulse function (above), the signal for each eigenmode is represented by a delayed-differential equation (DDE), solved in Fourier space to give solutions for the weights at time *t* of the *μ*^th^ mode *a*_*μ*_(*t*):

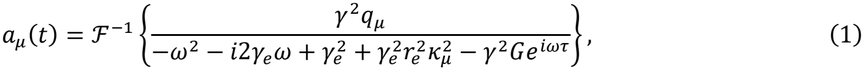

Where *F*^−1^ is the inverse Fourier transform, *ω* is angular frequency, *q*_*μ*_ is the amplitude of the stimulation expressed in mode space, the four Robinson model parameters *p* ∈ (*γ*_*e*_, *r*_*e*_, *τ, G*) describe physiological processes affecting cortical neural dynamics (effective damping rate, characteristic axon range, mean cortico-thalamic axon delay, and cortico-thalamic gain, respectively), and the eigenvalue of each mode 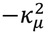 (which implies eigenmodes of different eigenvalues have different temporal responses). The model parameters were adopted from Ref.^14^. However, we observed that *γ*_*e*_ = 116 s^−1^ yielded dynamics decaying faster than the data. Thus, we searched for a pair of cortical propagation parameters (*γ*_*e*_, *r*_*e*_) that best explain the data.

We ran simulations using the initial peak of activity *ϕ*(***r***, *t*\*) as initial conditions for a range of *γ*_*e*_ (5 s^−1^ to 150 *s*^−1^ with 61 evenly spaced increments) and *r*_*e*_ (5 mm to 200 mm with 60 evenly spaced increments) values. We assessed fit as the temporally averaged spatial correlation ⟨corr (*ϕ*(***r***, *t*), *ϕ*^sim^(***r***, *t*))⟩ _*t*_ . By searching the parameter space in the three stimulation locations, no overall best-fit parameters were identified (Supplementary Fig. 2). However, it appeared that the optimal values of *γ*_*e*_ and *r*_*e*_ covaried, suggesting that a shared mean axonal velocity defined by *v*_*e*_ = *γ*_*e*_*r*_*e*_ may be consistent across locations. Hence, for each location and value of *γ*_*e*_, we extracted the best fit *r*_*e*_, and identified that a velocity of *v*_*e*_ = 2.5 ± 0.5 m/s is best correlated with the data. Therefore, we fixed *r*_*e*_ = 84 mm according to the literature and adopted the average best-fit value for simulations from all three simulations at this value, giving *γ*_*e*_ = 25 s^−1^.

### Eigenmode calculation, decomposition, and quantities

Eigenmodes, *m*_*μ*_(***r***), were calculated from the FreeSurfer fs-LR 32k surface template (a symmetrical triangular mesh composed of 32,492 vertices for each hemisphere). We used a mask excluding the medial walls, as used by Pang et al., 2023^19^ and constructed a distance-weighted discretisation of the Laplace-Beltrami operator using the triangular mesh. The discrete representation is implemented as

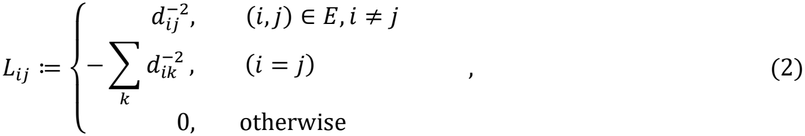

where *E* is an edge of the mesh connecting vertices (*i, j*) and *d*_*ij*_ is the Euclidean distance between the vertices. We calculated the eigenmodes and eigenvalues with MATLAB’s *eigs* algorithm, solving 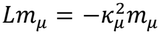. While this method does not account for the non-homogeneous surface area of triangles in the mesh, it allows for the convenient vector definition of orthonormality 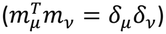.

Eigenmode decomposition methods from Pang et al., 2023^19^ were used at each time step, solving for the mode weights *a*_*μ*_(*t*) = *∫*_Ω_ *m*_*μ*_(***r***)*ϕ*(***r***, *t*) d**r** on the cortical surface Ω to represent the signal *ϕ*(***r***, *t*) such that

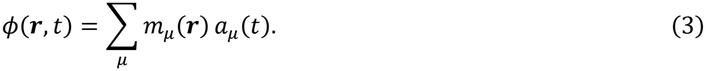

The mode signal contribution was defined by total energy, 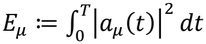, where *T* is the observation window (250 ms). To relate the total energy to the initial signal in each mode, *q*_*μ*_, the unique temporal response of each mode (governed by eigenvalue 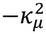 in Eq. (1)) must be accounted for. We derived a theoretical relationship (see Supplementary Information) relating the initial amplitude *q*_*μ*_ from Eq. (1) to the total energy *E*_*μ*_ such that

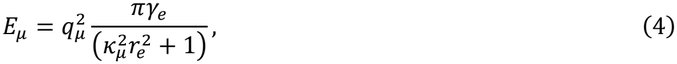

where we define the correction factor 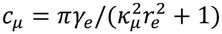, such that 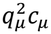 provides a prediction for total energy *E*_*μ*_. Note that we take *q*_*μ*_ = *a*_*μ*_(*t*\*) to set the initial conditions.

To measure the relative contribution of each mode to the cortex-wide signal, we defined energy fraction as the cumulative integral of mode weight 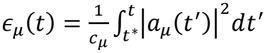 from the time of first peak *t*\*. Unless otherwise specified, we normalised *E*_*μ*_ and *ϵ* _*μ*_ in all visualisations with 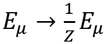, where 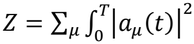 is the total amplitude of the cortex-wide response.

### Nulls: spatial and temporal shuffles and eigenstrapping

To provide a null model of non-biological data statistically matched to our EEG data, we performed a spatial and temporal shuffle of the spatiotemporal time-series *ϕ*(***r***, *t*). The order of spatial vertices [1, …, *V*] or timepoints [1, …, *T*] was randomized, creating white-noise distributed spatial/temporal activity. We further created two spatial-autocorrelation-preserving (SAP) null models via eigenstrapping^23^; one creating a new transformation at each timestep (SAP-ts, temporal shuffling), and one applying the same transformation at each timestep (SAP-tc, temporal continuity).

### Nodal sets and domains

Nodal sets are defined as the location where the amplitude of each mode is zero, which can be approximated numerically on a triangular mesh as the vertices of a given mode that are connected to vertices of different signs (positive/negative)^52^. To account for 2D shapes where multiple domains may meet at a vertex, we relaxed the formal definition to calculate the nodal set, *N*_*μ*_, as all vertices where 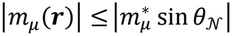, where 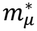 is the maximum amplitude of that mode, and the angular threshold *θ*_*N*_ = *π*/16 allows a narrow strip around zero amplitude to be classified as the nodal set.

To calculate non-nodal signal in each mode (NNS_μ_), we created a mask for the nodal set of each mode, and determined the total fraction of signal in *ϕ*(***r***, *t*\*) that was contained in the mask

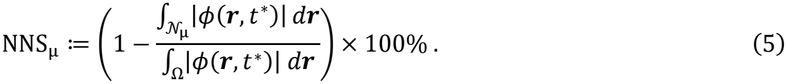

### Orthogonal matching pursuit

To quantify the NFT predicted features of eigenmodes undergoing damped wave oscillations in the data, we implemented orthogonal matching pursuit^26,27^ (OMP, Supplementary Fig. 10). OMP fits a sparse representation of a signal using a dictionary of candidate spatiotemporal basis functions, termed “atoms”. At each iteration, the residual signal not explained by the current reconstruction is projected onto all atoms in the dictionary, and the atom with the largest contribution is selected to be included in the representation. After selection, the coefficients of all selected atoms are recalculated using least-squares fit, producing an orthogonal update of the residual. This is repeated until a specified number of atoms *N*_*a*_ has been selected.

Following the eigenmode decomposition of Eq. (3), OMP was applied to the time-series of mode weights *a*_*μ*_(*t*). The dictionary was constructed from damped cosine waves 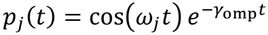, where *ω*_*j*_ is the candidate oscillation frequency and *γ*_omp_ is the fixed decay rate. Each temporal function was paired with every cortical eigenmode *m*_i_(***r***) yielding a dictionary of atoms *ξ*_*ij*_(***r***, *t*) = *m*_*i*_(***r***)*p*_*j*_(*t*) to decompose *ϕ*(***r***, *t*).

To permit an arbitrary phase for each cosine component, we used a Hilbert transform for the damped waves 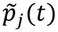. Consequently, each selected atom had a complex coefficient 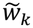, and the reconstructed signal was obtained from the real component of the resulting expansion,

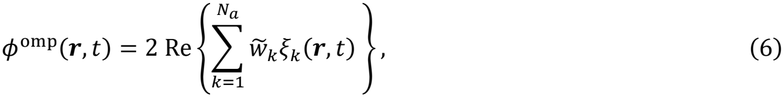

where each selected atom *ξ*_*k*_(***r***, *t*) reflects a particular mode-frequency pair (*i, j*), and the real weight 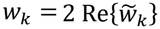 reflects the relative contribution of that atom. To assess the goodness of fit at each iteration of the OMP, *ϕ*^omp^(***r***, *t*) was compared to the underlying cortex-wide signal *ϕ*(***r***, *t*) via the percent of energy explained

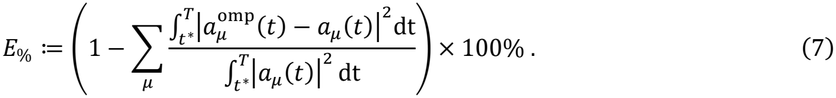

For the input damped cosine waves *p*_*j*_(*t*), we chose the set of frequencies *ω*_*j*_ to be from 0 Hz to 64 Hz, with a spacing of 4 Hz (digital frequency resolution with a 250 ms window), after identifying that frequencies above 64 Hz provided negligible additional explanatory power. A range of decay rates were explored, and preliminary analysis (Supplementary Fig. 14) determined that *γ*_omp_ = 12 *s*^−1^ explained a high percentage of the signal in both the data and models (64 % and 87 % respectively).

We found that *N*_*a*_ = 225 atoms are sufficient to accurately reflect the simulations and data (Fig. 7), greatly reducing the dimensionality of the data from approximately 10^7^ data points (i.e., V = 32,492 vertices and T = 250 timesteps) to approximately 10^2^ atom weights.

### Ethics statement

The present study involved secondary analysis of deidentified derivatives from a previously published TMS-EEG data originally reported by Rosanova et al. 2009. The original study was approved by the local ethics committee of the Hospital Luigi Sacco, Università degli Studi di Milano, and all participants provided written informed consent before participation. No additional participant recruitment or data collection was performed for the present study.

### Statistical analysis

Statistical analyses were performed in MATLAB R2024b (MathWorks). Associations between two different quantities across eigenmodes (for example, initial amplitude and total energy, or mode number and peak frequency) were assessed with Spearman’s rank correlation (*ρ*), because these quantities span orders of magnitude and are not expected to be linearly related. Similarity between mode-energy profiles (Supplementary Fig. 7B) was quantified with Pearson’s r, as for correlations of spatial profiles. Unless stated otherwise, n = 75 modes. 95% confidence intervals (CIs) for correlations were computed with the Fisher z-transformation (Bonett–Wright standard error for *ρ*). Trial-to-trial correlations within and between sites were compared with a two-sample t-test, reporting the CI of the difference in means and Cohen’s d. For surrogate tests, p is the fraction of surrogates at least as strong as the observed value. Correlation tests and t-tests were two-sided and surrogate tests one-sided (α = 0.05), without correction for multiple comparisons.

## Data availability

Code and computational materials required to reproduce the principal analyses and illustrative simulations presented in this study are publicly available at https://github.com/LachlanHamilton/TMSxEigenmodes and will be archived on Zenodo upon acceptance.

Modelling data can be generated with the provided code or provided by the corresponding author. EEG data are not openly available due to privacy restrictions but may be made available upon agreement with authors SC and MR.

## Authors contributions

L.H.W.H. conceptualized the study framework, performed analyses, wrote the first draft, and handled manuscript revisions. N.J.S. assisted with analysis and designed OMP methodology. J.C.P. and S.M.L. assisted with the study design and analysis. R.P., S.N., A.Z., M.B., T.N., and H.Y.L. assisted with manuscript writing and conceptualization. S.C. and M.R. provided data and TMS-EEG expertise, aided data analysis, conceptualization and manuscript writing. L.C. and J.A.R. supervised the project, contributed to conceptualization, manuscript writing, and revisions.

## Acknowledgements

We acknowledge and thank F. Rist, M. Watson, O. Thompson, A. Wilson, A. Stilgoe, and H. Rubinsztein-Dunlop for insightful discussions about the work.

## References

1. Cocchi, L. et al. Dissociable effects of local inhibitory and excitatory theta-burst stimulation on large-scale brain dynamics. J. Neurophysiol. 113, 3375–3385 (2015).

2. Cocchi, L. et al. A hierarchy of timescales explains distinct effects of local inhibition of primary visual cortex and frontal eye fields. eLife 5, e15252 (2016).

3. Gollo, L. L., Roberts, J. A. & Cocchi, L. Mapping how local perturbations influence systems-level brain dynamics. NeuroImage 160, 97–112 (2017).

4. Seguin, C., van den Heuvel, M. P. & Zalesky, A. Navigation of brain networks. Proc. Natl. Acad. Sci. 115, 6297–6302 (2018).

5. Seguin, C. et al. Communication dynamics in the human connectome shape the cortex-wide propagation of direct electrical stimulation. Neuron 111, 1391–1401.e5 (2023).

6. Momi, D. et al. Network-level macroscale structural connectivity predicts propagation of transcranial magnetic stimulation. NeuroImage 229, 117698 (2021).

7. Momi, D., Wang, Z. & Griffiths, J. D. TMS-evoked responses are driven by recurrent large-scale network dynamics. eLife 12, e83232 (2023).

8. Momi, D. et al. Stimulation mapping and whole-brain modeling reveal gradients of excitability and recurrence in cortical networks. Nat. Commun. 16, 3222 (2025).

9. Roberts, J. A. et al. The contribution of geometry to the human connectome. NeuroImage 124, 379–393 (2016).

10. Griffith, J. S. A field theory of neural nets: I: Derivation of field equations. Bull. Math. Biophys. 25, 111–120 (1963).

11. Muller, L., Chavane, F., Reynolds, J. & Sejnowski, T. J. Cortical travelling waves: mechanisms and computational principles. Nat. Rev. Neurosci. 19, 255–268 (2018).

12. Cruddas, J., Pang, J. C. & Fornito, A. Cortical traveling waves in time and space: Physics, physiology, and psychology. Neuron 114, 985–1005 (2026).

13. Robinson, P. A., Rennie, C. J. & Wright, J. J. Propagation and stability of waves of electrical activity in the cerebral cortex. Phys. Rev. E 56, 826–840 (1997).

14. Robinson, P. A. et al. Eigenmodes of brain activity: Neural field theory predictions and comparison with experiment. NeuroImage 142, 79–98 (2016).

15. Robinson, P. A., Rennie, C. J. & Rowe, D. L. Dynamics of large-scale brain activity in normal arousal states and epileptic seizures. Phys. Rev. E 65, 041924 (2002).

16. El Zghir, R. K., Gabay, N. C. & Robinson, P. A. Unified theory of alpha, mu, and tau rhythms via eigenmodes of brain activity. Front. Comput. Neurosci. 18, (2024).

17. Kerr, C. C., Rennie, C. J. & Robinson, P. A. Physiology-based modeling of cortical auditory evoked potentials. Biol. Cybern. 98, 171–184 (2008).

18. Zobaer, M. S. et al. K-complexes, spindles, and ERPs as impulse responses: unification via neural field theory. Biol. Cybern. 111, 149–164 (2017).

19. Pang, J. C. et al. Geometric constraints on human brain function. Nature 1–9 (2023) doi:10.1038/s41586-023-06098-1.

20. Massimini, M. et al. Sleep-like cortical dynamics during wakefulness and their network effects following brain injury. Nat. Commun. 15, 7207 (2024).

21. Rosanova, M. et al. Natural Frequencies of Human Corticothalamic Circuits. J. Neurosci. 29, 7679–7685 (2009).

22. Kim, J. W. & Robinson, P. A. Compact dynamical model of brain activity. Phys. Rev. E 75, 031907 (2007).

23. Koussis, N. C. et al. Generation of surrogate brain maps preserving spatial autocorrelation through random rotation of geometric eigenmodes. Imaging Neurosci. 3, IMAG.a.71 (2025).

24. Gabay, N. C., Babaie-Janvier, T. & Robinson, P. A. Dynamics of cortical activity eigenmodes including standing, traveling, and rotating waves. Phys. Rev. E 98, 042413 (2018).

25. El-Zghir, R. K., Gabay, N. C. & Robinson, P. A. Modal-Polar Representation of Evoked Response Potentials in Multiple Arousal States. Front. Hum. Neurosci. 15, (2021).

26. Pati, Y. C., Rezaiifar, R. & Krishnaprasad, P. S. Orthogonal matching pursuit: recursive function approximation with applications to wavelet decomposition. in Proceedings of 27th Asilomar Conference on Signals, Systems and Computers 40–44 vol.1 (1993). doi:10.1109/ACSSC.1993.342465.

27. Tropp, J. A. Greed is good: algorithmic results for sparse approximation. IEEE Trans. Inf. Theory 50, 2231–2242 (2004).

28. Wagner, A. Analysis of Drumbeats - Interaction between Drummer, Drumstick and Instrument. (KTH, 2006).

29. Siu, P. H. et al. Structural Eigenmodes of the Brain to Improve the Source Localization of EEG: Application to Epileptiform Activity. Adv. Sci. 13, e16802 (2026).

30. Cona, F., Zavaglia, M., Massimini, M., Rosanova, M. & Ursino, M. A neural mass model of interconnected regions simulates rhythm propagation observed via TMS-EEG. NeuroImage 57, 1045–1058 (2011).

31. Barnes, V. et al. Regional heterogeneity shapes macroscopic wave dynamics of the human and non-human primate cortex. 2026.01.22.701178 Preprint at 10.64898/2026.01.22.701178 (2026).

32. Babaie-Janvier, T. & Robinson, P. A. Neural Field Theory of Corticothalamic Attention With Control System Analysis. Front. Neurosci. 13, (2019).

33. Phogat, R. et al. A unified model of cortico-hippocampal interactions through neural field theory. 2025.09.07.674721 Preprint at 10.1101/2025.09.07.674721 (2025).

34. Russo, S. et al. Thalamic feedback shapes brain responses evoked by cortical stimulation in mice and humans. Nat. Commun. 16, 3627 (2025).

35. Lomi, F. et al. Distinct cortical excitability and connectivity profiles within the human SMA complex. 2026.01.30.702764 Preprint at 10.64898/2026.01.30.702764 (2026).

36. Bastiaens, S. P., Momi, D. & Griffiths, J. D. A comprehensive investigation of intracortical and corticothalamic models of the alpha rhythm. PLOS Comput. Biol. 21, e1012926 (2025).

37. Mansour, L. S. et al. Eigenmodes of the brain: revisiting connectomics and geometry. 2024.04.16.589843 Preprint at 10.1101/2024.04.16.589843 (2024).

38. Robinson, P. A. Near-critical corticothalamic eigenmodes: Effects of nonuniform connectivity on modes, activity, and communication channels. Phys. Rev. E 111, 014404 (2025).

39. Vohryzek, J., Sanz-Perl, Y., Kringelbach, M. L. & Deco, G. Human brain dynamics are shaped by rare long-range connections over and above cortical geometry. Proc. Natl. Acad. Sci. 122, e2415102122 (2025).

40. Maran, R., Müller, E. J. & Fulcher, B. D. Modeling the influences of non-local connectomic projections on geometrically constrained cortical dynamics. Preprint at 10.48550/arXiv.2506.19800 (2025).

41. Atalay, A. S., Fecchio, M. & Edlow, B. L. Visualizing effective connectivity in the human brain. Brain Stimul. Basic Transl. Clin. Res. Neuromodulation 18, 1254–1256 (2025).

42. Atasoy, S., Donnelly, I. & Pearson, J. Human brain networks function in connectome-specific harmonic waves. Nat. Commun. 7, 10340 (2016).

43. Naze, S., Proix, T., Atasoy, S. & Kozloski, J. R. Robustness of connectome harmonics to local gray matter and long-range white matter connectivity changes. NeuroImage 224, 117364 (2021).

44. Lemaréchal, J.-D. et al. A brain atlas of axonal and synaptic delays based on modelling of cortico-cortical evoked potentials. Brain 145, 1653–1667 (2022).

45. Jirsa, V. K. & Haken, H. Field Theory of Electromagnetic Brain Activity. Phys. Rev. Lett. 77, 960–963 (1996).

46. Roberts, J. A. & Robinson, P. A. Modeling distributed axonal delays in mean-field brain dynamics. Phys. Rev. E 78, 051901 (2008).

47. Jirsa, V. K. Neural Field Dynamics with Local and Global Connectivity and Time Delay. Philos. Trans. Math. Phys. Eng. Sci. 367, 1131–1143 (2009).

48. Zrenner, C., Desideri, D., Belardinelli, P. & Ziemann, U. Real-time EEG-defined excitability states determine efficacy of TMS-induced plasticity in human motor cortex. Brain Stimulat. 11, 374–389 (2018).

49. Schaworonkow, N., Triesch, J., Ziemann, U. & Zrenner, C. EEG-triggered TMS reveals stronger brain state-dependent modulation of motor evoked potentials at weaker stimulation intensities. Brain Stimulat. 12, 110–118 (2019).

50. Fornito, A., Zalesky, A. & Breakspear, M. The connectomics of brain disorders. Nat. Rev. Neurosci. 16, 159–172 (2015).

51. Biabani, M. et al. Characterising the contribution of auditory and somatosensory inputs to TMS-evoked potentials following stimulation of prefrontal, premotor, and parietal cortex. Imaging Neurosci. 2, 1–23 (2024).

52. Brian Davies, E., Gladwell, G. M. L., Leydold, J. & Stadler, P. F. Discrete nodal domain theorems. Linear Algebra Its Appl. 336, 51–60 (2001).

