## Supplementary Material for "Geometric and non-geometric contributions to cortex-wide responses following local neural perturbation"


**Supplementary documents:**


Supplementary Text: pp. 1-4
Supplementary Figure 1: p. 5
Supplementary Figure 2: p. 5
Supplementary Figure 3: p. 6
Supplementary Figure 4: p. 7
Supplementary Figure 5: p. 7
Supplementary Figure 6: p. 8
Supplementary Figure 7: p. 8
Supplementary Figure 8: p. 9
Supplementary Figure 9: p. 9
Supplementary Figure 10: p. 10
Supplementary Figure 11: p. 10
Supplementary Figure 12: p. 11
Supplementary Figure 13: p. 12
Supplementary Figure 14: p. 12

### Supplementary Text

**Constructing time-averaged signals.** We used data from Rosanova et al., 2009[1] from 6 healthy participants who underwent concurrent single-pulse TMS and EEG sessions. TMS was applied to three distinct gyral regions in the occipital, parietal, and frontal regions. These cortical regions were defined using individual anatomical targeting (based on a T1-weighted image and neuronavigation). The precise target and methodology are as previously described[1]. A 60-channel TMS-compatible EEG system acquired an artefact-free signal from 8 ms after stimulation. The EEG auditory artefact arising from the TMS pulses was attenuated by providing participants with earphones that played a frequency-matched noise at a personalised volume. Somatosensory artefacts were reduced by placing a foam barrier between the TMS coil and the scalp. Different stimulation intensities were used for each participant. We reported the intensity as the predicted electric field at the peak of the targeted gyrus.

The EEG signal was source=reconstructed (signal filtered 2 Hz-80 Hz and down-sampled to 1 ms resolution) onto a bi-hemispheric 3004 vertex cortical mesh (1502 vertices per brain hemisphere). The signal from each of these vertices was then mapped onto the left-right-symmetric FreeSurfer 64k fsaverage cortical mesh, which has 32,492 vertices per hemisphere. We mapped the activity from the source-reconstruction mesh to the FreeSurfer mesh using a within-hemisphere Gaussian kernel of width $\sigma = 5\ \mathrm{mm}$.

We calculated the average cortical response following TMS ($\phi(\boldsymbol{r}, t)$) by averaging the spatiotemporal responses in each targeted location from all participants and stimulation intensities. The responses were not normalised to avoid downweighing the higher-signal-to-noise high-intensity trials. Supplementary Fig. 12 demonstrates greater self-similarity in high-intensity trials and an overall positive correlation between participants and intensity. This approach produced a grand average time series for each location, estimating the consistent cortical activity elicited by TMS.

**Corticothalamic model implementation.** We adopted the Robinson NFT formalism for cortical activity[2], where propagation is represented by a damped wave equation of the form:

$$\left[\frac{\partial^2}{\partial t^2} + 2\gamma_e \frac{\partial}{\partial t} + \gamma_e^2 - r_e^2 \gamma_e^2 \nabla^2\right] \phi(\boldsymbol{r}, t) = \gamma_e^2 Q(\boldsymbol{r}, t), \tag{1}$$

where $\gamma_e$ is an effective damping rate and $r_e$ is the characteristic axon range in the excitatory population of the cortex. The field $\phi(\boldsymbol{r}, t)$ is the cortical activity, representing afferent activity at location $\boldsymbol{r}$ and time $t$. $\nabla^2$ is the Laplacian embedded in the cortex (on a curved surface, the Laplace-Beltrami operator), describing translationally invariant distance-weighted connections. $Q(\boldsymbol{r}, t)$ is the source firing rate activity, describing all inputs to the cortex. This includes excitatory-to-excitatory activity, cortico-thalamic feedback, and any externally driven activity.

Recent work approximated the source activity to be input to the cortex[3], without feedback. We adopted this, and included a simple linear thalamic response term from another compact dynamic model[4], giving:

$$Q(\boldsymbol{r}, t) \approx G\phi(\boldsymbol{r}, t - \tau) + \mathrm{I}(\boldsymbol{r}, t). \tag{2}$$

Here, the first term represents simple thalamic feedback, with the signal from the cortex going through the thalamus and returning to the cortex with a delay $\tau$ in the same spatial configuration but scaled by gain $G$. The second term $\mathrm{I}(\boldsymbol{r}, t)$ is the direct cortical input from TMS. The TMS pulse duration is short ($\sim 0.28\ \mathrm{ms}$) when compared to the time-scale of measured EEG activity ($1 - 200\ \mathrm{Hz}$, with the fastest wave duration ~$5\ \mathrm{ms}$). Therefore, we approximated the pulse as an impulse response,

$$\mathrm{I}(\boldsymbol{r}, t) = \mathrm{I}_0(\boldsymbol{r})\delta(t), \tag{3}$$

where the spatial profile $\mathrm{I}_0(\boldsymbol{r})$ (chosen to be a Gaussian in our study) is applied at exactly $t = 0$ (where $\delta(t)$ is the dirac-delta function).

The form of Eq. 1 with the given source activity Eq. 2 can be solved using numerical integration with the initial conditions from Eq. 3. However, the current form is separable into spatial and temporal components — i.e. $[\mathcal{D}_x + \mathcal{D}_t]\phi(\boldsymbol{r}, t) = Q(\boldsymbol{r}, t)$ allows a solution with $\phi(\boldsymbol{r}, t) = X(x)T(t)$. Furthermore, Fourier methods and eigenmode decomposition allow for an algebraic solution[3], simplifying the system. To find the separable solutions, first we use the eigenmodes of the Laplacian, which obey

$$\nabla^2 m_\mu(\boldsymbol{r}) = -\kappa_\mu^2 m_\mu(\boldsymbol{r}), \tag{4}$$

where $-\kappa_\mu^2$ is the eigenvalue of the $\mu^{\mathrm{th}}$ mode. They satisfy the orthonormal property $\int m_\mu(\boldsymbol{r}) m_\nu(\boldsymbol{r})\, \mathrm{d}\mathbf{r} = \delta_{\mu\nu}$, where $\delta_{\mu\nu} = 1$ if $\mu = \nu$, and 0 otherwise. Thus, the modes decompose the spatial map of activity into mode weights, where the spatiotemporal field is represented by

$$\phi(\boldsymbol{r}, t) = \sum_{\mu} m_{\mu}(\boldsymbol{r}) a_{\mu}(t) . \tag{5}$$

Likewise, the input activity decomposes to $\mathrm{I}_0(\boldsymbol{r}) = \sum_{\nu} m_{\nu}(\boldsymbol{r}) \, q_{\nu}$, where $q_{\nu}$ is the initial mode weights. In the data, we assume that $q_{\nu} = a_{\nu}(t^*)$. When we apply Eq. 4 and 5 to Eq. 1, we obtain a wave-equation for the modes:

$$\sum_{\mu} m_{\mu}(\boldsymbol{r}) \left[ \frac{\partial^2}{\partial t^2} + 2\gamma_e \frac{\partial}{\partial t} + \gamma_e^2 + r_e^2 \gamma_e^2 \kappa_{\mu}^2 \right] a_{\mu}(t) = \sum_{\nu} m_{\nu}(\boldsymbol{r}) \left( \gamma_e^2 G a_{\nu}(t - \tau) + \gamma_e^2 q_{\nu} \delta(t) \right) . \tag{6}$$

Note that there is no interaction between the different modes, therefore we can find the equation for each specific mode $\mu$ by applying $\int m_{\mu}(\boldsymbol{r}) \ldots \mathrm{d}\mathbf{r}$ to both sides and using the orthonormal property of the modes. This reduces the PDE into a separable DDE for each mode $\mu$:

$$\left[ \frac{\partial^2}{\partial t^2} + 2\gamma_e \frac{\partial}{\partial t} + \gamma_e^2 + r_e^2 \gamma_e^2 \kappa_{\mu}^2 \right] a_{\mu}(t) = \gamma_e^2 G a_{\mu}(t - \tau) + \gamma_e^2 q_{\mu} \delta(t) . \tag{7}$$

This wave equation can be implemented numerically using delay-differential equation solving schemes (e.g. MATLAB’s *dde23*). However, by applying a Fourier transform to this equation, the approximation of the TMS pulse as an impulse allows an algebraic representation of mode response:

$$\left[ -\omega^2 - i\omega 2\gamma_e + \gamma_e^2 + r_e^2 \gamma_e^2 \kappa_{\mu}^2 - \gamma_e^2 G e^{i\omega\tau} \right] \hat{a}_{\mu}(\omega) = \gamma_e^2 q_{\mu}. \tag{8}$$

Here $\hat{a}_{\mu}(\omega)$ is the complex amplitude of each frequency in the signal. Therefore, for a given weight in a mode produced by the input $q_{\mu}$, the resulting dynamics is given by:

$$\hat{a}_{\mu}(\omega) = \frac{\gamma_e^2}{-\omega^2 - i\omega 2\gamma_e + \gamma_e^2 + r_e^2 \gamma_e^2 \kappa_{\mu}^2 - \gamma_e^2 G e^{i\omega\tau}} \; q_{\mu}. \tag{9}$$

The denominator describes how the different parameters $p \in (\gamma_e, r_e, \tau, G)$ affect the magnitude of response the frequency $\omega$ (as the denominator shrinks, the response increases, with resonances appearing for values of $\omega$). Because the denominator includes the eigenvalue of each mode, $-\kappa_{\mu}^2$, each mode is expected to respond with a different frequency profile. In the absence of cortico-thalamic gain and decay, a natural frequency can be defined as $\omega_0^2 = \gamma_e^2 + r_e^2 \gamma_e^2 \kappa_{\mu}^2$. Lastly, the amplitude introduced by the TMS, $q_{\mu}$, does not affect the response frequency, only the amplitude of the response.

We simulated model time series by numerically taking the inverse Fourier transform of Eq. 9, and we confirmed consistency with Eq. 7 when initial conditions represented the $\delta(t)$ input.

**Eigenvalue correction factor.** The NFT formulation provides a generative model that describes how brain activity evolves from initial conditions. We predicted that the amount of the initial signal in a mode $q_{\mu}$ relates to the total activity in that mode. We define total activity by:

$$E_{\mu} = \int_0^{\infty} \left| a_{\mu}(t) \right|^2 dt. \tag{10}$$

The Plancherel theorem equates Eq. 10 to

$$E_{\mu} = \int_{-\infty}^{\infty} \left| \hat{a}_{\mu}(\omega) \right|^2 d\omega, \tag{11}$$

which for the case of no thalamic gain $G = 0$, inserting Eq. 9 into Eq. 11 gives

$$E_{\mu} = q_{\mu}^2 \int_{-\infty}^{\infty} \frac{1}{\left[ \left( 1 - \frac{i\omega}{\gamma_e} \right)^2 + r_e^2 \kappa_{\mu}^2 \right] \left[ \left( 1 + \frac{i\omega}{\gamma_e} \right)^2 + r_e^2 \kappa_{\mu}^2 \right]} d\omega. \tag{12}$$

Using a result from Gradshteyn and Ryzhik 2007 (3.264.2), and recognising that the integrand in Eq. 12 is even about $\omega = 0$, we obtain

$$E_{\mu} = q_{\mu}^2 \frac{\pi \gamma_e}{\left( \kappa_{\mu}^2 r_e^2 + 1 \right)}. \tag{13}$$

Therefore, initial amplitude and total energy are interrelated via Eq. 13, from which we define $c_\mu = \pi\gamma_e/\left(\kappa_\mu^2 r_e^2 + 1\right)$ as the correction factor. Note that $q_\mu^2 = \left|a_\mu(t^*)\right|^2$ based on the eigenmode decomposition notation in the main text, however, the result holds for any input $q_\mu$.

We remark that the mode eigenvalues scale their relative amplitudes in the signal, explaining the prevalence of higher-wavelength modes. This correction factor has several limitations; most notably, the lack of cortico-thalamic feedback, the assumption that activity before the stimulus (from $-\infty \leq t \leq 0$) can be ignored, and the assumption that the observed time $T$ used to estimate $E_\mu$ is long enough to approximate $t \rightarrow \infty$. This final assumption depends on the decay term $\gamma_e$, and observation window $T$, however our results (Fig. 6**D**) were robust for low decay ($\gamma_e < 10\ \mathrm{s}^{-1}$) and $T = 250\ \mathrm{ms}$.

**References**:


1. Rosanova, M. *et al.* Natural Frequencies of Human Corticothalamic Circuits. *J. Neurosci.* **29**, 7679–7685 (2009).
2. Robinson, P. A., Rennie, C. J. & Wright, J. J. Propagation and stability of waves of electrical activity in the cerebral cortex. *Phys. Rev. E* **56**, 826–840 (1997).
3. Pang, J. C. *et al.* Geometric constraints on human brain function. *Nature* 1–9 (2023) doi:10.1038/s41586-023-06098-1.
4. Kim, J. W. & Robinson, P. A. Compact dynamical model of brain activity. *Phys. Rev. E* **75**, 031907 (2007).

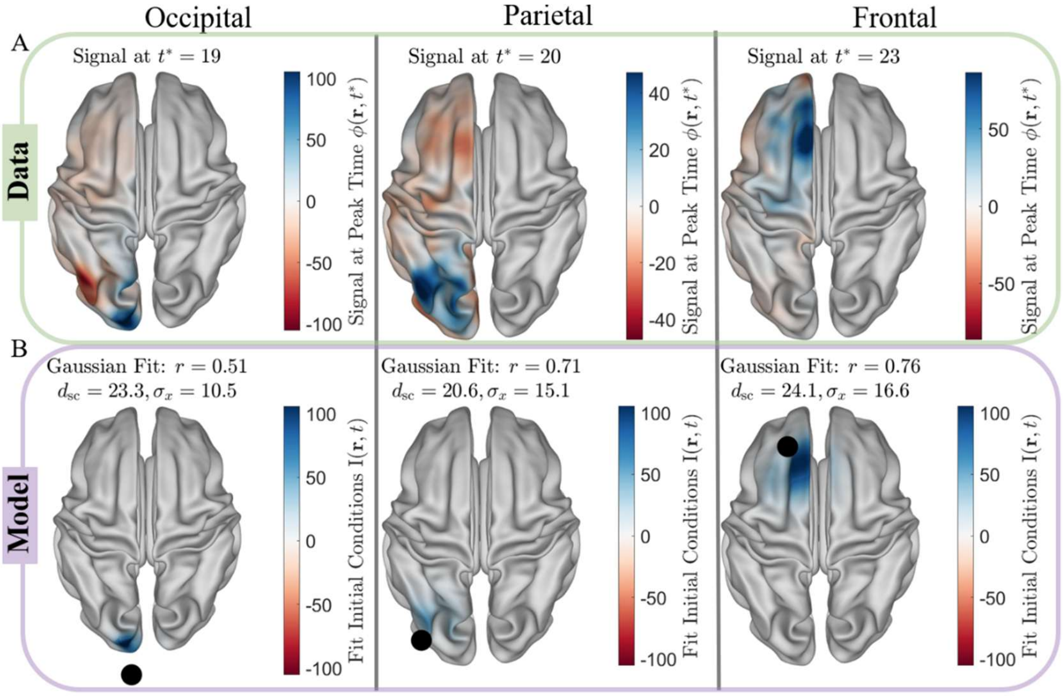


**Supplementary Figure 1:** *Gaussian TMS fit of the first global peak.* **A.** The spatial map of the empirical TMS response at the first global peak time $t^*$ reported for each location: $19$ ms for the occipital target, $20$ ms for the parietal target, and $23$ ms for the frontal target. Colour reflects average source-reconstructed EEG, where blue is positive, red is negative. **B.** Spatial map of the best Gaussian fit applied to each cortical location. The black dot represents the best-fitting location of the TMS source. The fit spatial scale, $\sigma_x$, the distance between the TMS source and the closest cortical vertex, $d_{sc}$, and the overall correlation between the Gaussian fit and data, $r$, is reported above. Colour reflects the signal strength, normalised by total signal $\mathrm{I}(r)/\int \mathrm{I}(r)dr$.

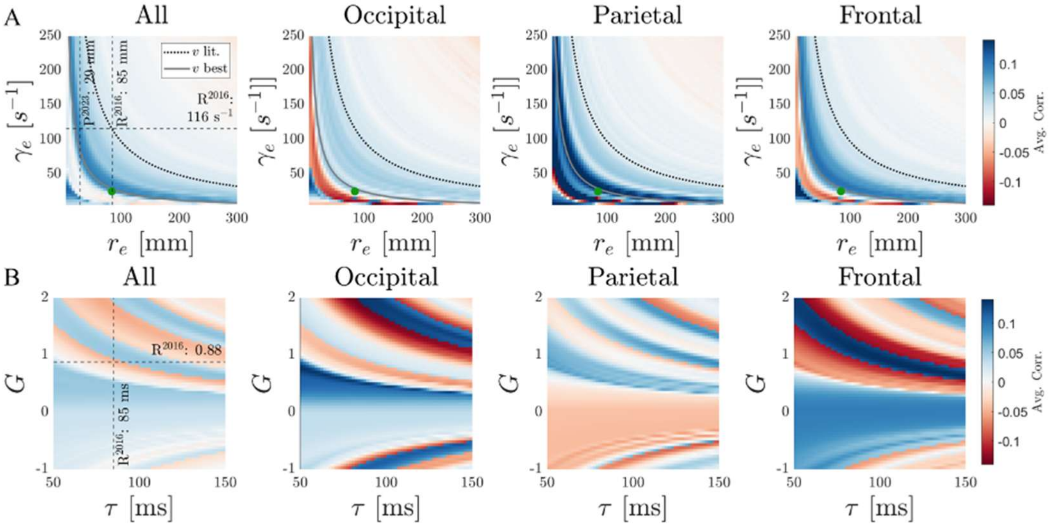


**Supplementary Figure 2**: *Wave parameters in the cortical model demonstrate a best-fit propagation speed.* **A.** Time-average correlation between simulations and data for the first $30$ ms of propagation (without thalamic influence), starting from the initial peak of activity $t^*$. An estimate for best-fit velocity $v_e = 2.5 \pm 0.5$ m/s was found by measuring the highest-correlation $r_e$ for each $\gamma_e$, and averaging $v_e = \gamma_e r_e$ across all $\gamma_e$ values. Simulation parameters are shown in green, reflecting the highest-correlated $\gamma_e = 25 \text{ s}^{-1}$ at the literature value $r_e = 84$ mm. **B**. Time-average correlation between simulations and data for $250$ ms of propagation varying $G$ and $\tau$ with fixed $(r_e, \gamma_e) = (84 \text{ mm}, 25 \text{ s}^{-1})$.

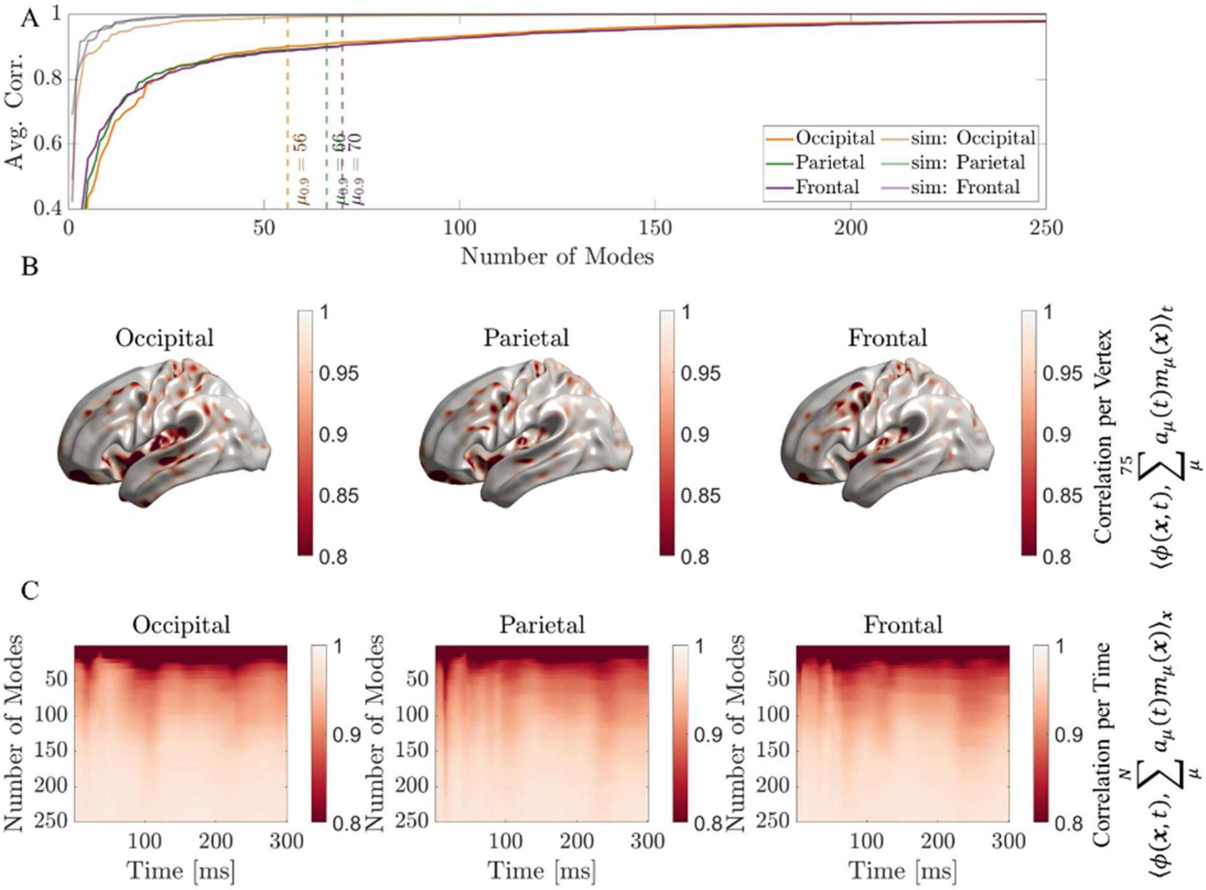



**Supplementary Figure 3:** *Unconstrained decomposition accuracy.* **A.** The spatial correlation averaged across the TMS responses as a function of the number of modes used in the decomposition. For the empirical data, the number of modes to reach a Pearson’s correlation of 0.9 is reported ($\mu_{0.9}$, vertical line, 70 modes). **B**. The time-averaged correlation at each vertex with a 250-mode decomposition. The location of inaccurate vertices is primarily around the lateral sulcus. **C.** The total spatial correlation at each point in time as a function of the number of modes. The response at given times (darker vertical bands) requires many modes for accurate decomposition, indicating spatial patterns of a higher frequency (e.g. from a concentrated pulse).

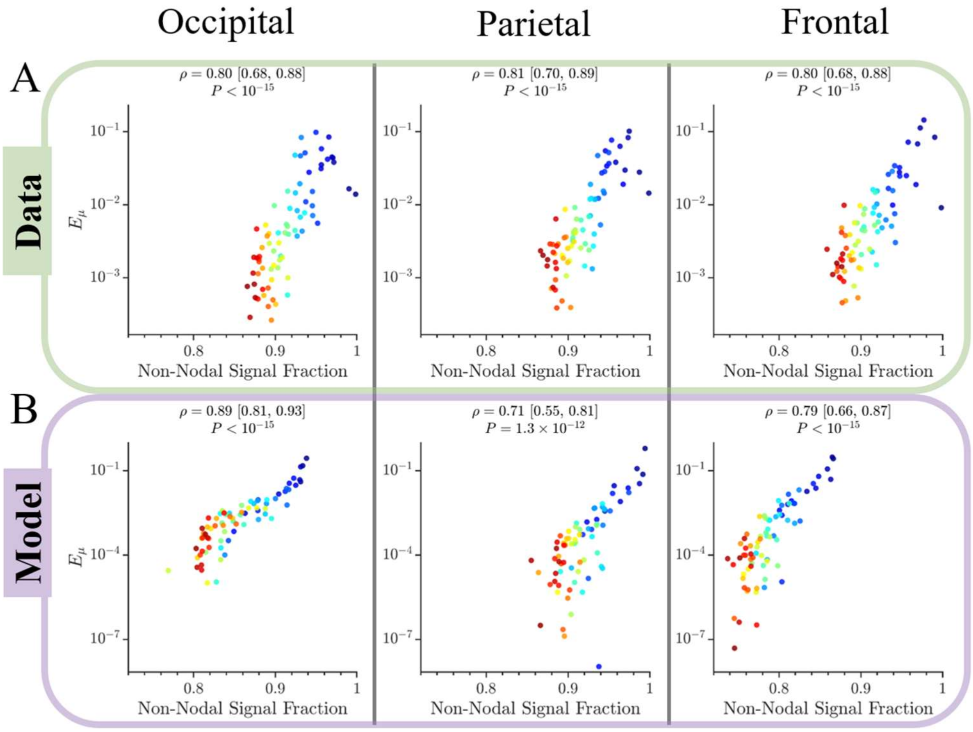


**Supplementary Figure 4:** *Prediction of total energy from nodal line overlap.* **A.** Relationship between the overlap of the initial condition with the nodal line of a mode, and the total signal in that mode. Overlap quantified by % of signal $a_\mu(t^*)^2$ that is not overlapping the nodal domain. Colour represents mode number $\mu$ from $1$ (shown in blue) to $75$ (shown in red). Rank correlation (Spearman’s coefficient $\rho$), 95% CI, and p-value are reported for the relationship. **B.** As per panel **A** but for the model results.

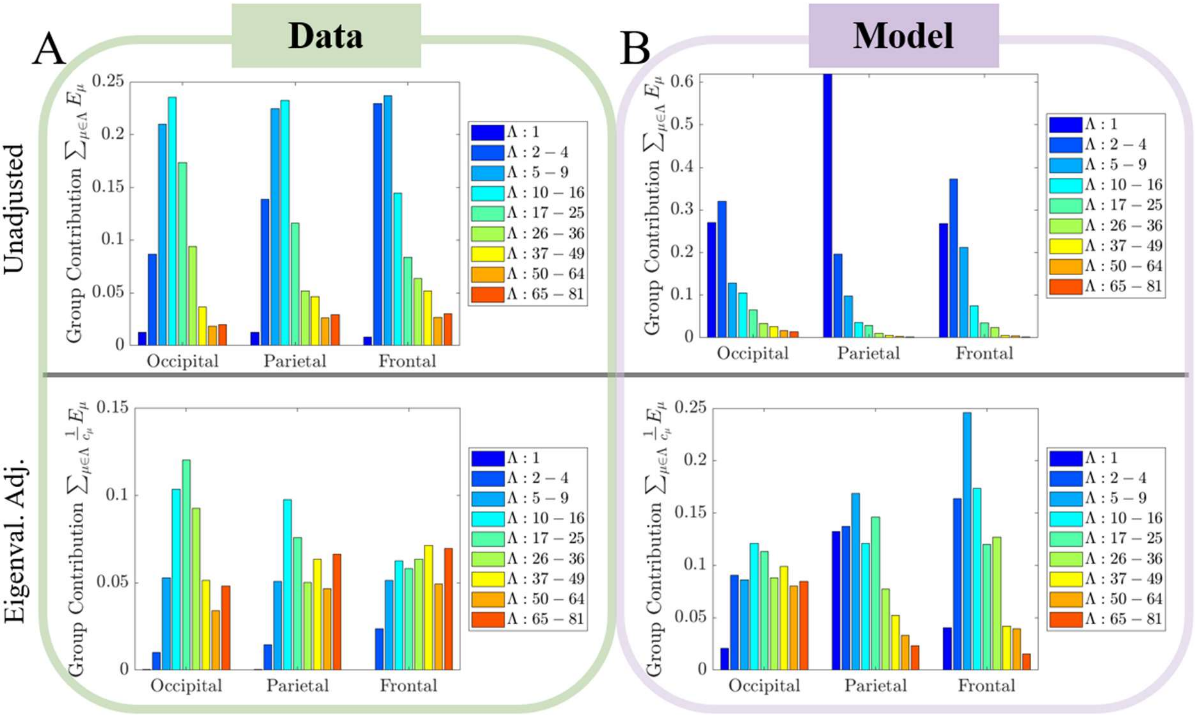


**Supplementary Figure 5:** *Total energy grouped by wavelength.* **A.** Total energy $E_\mu$ grouped by approximate spatial wavelength using eigengrouping based on spherical harmonics. Raw values (*upper*) reflecting total signal contribution by each eigengroup in the 250 ms following stimulation, and value scaled by wavelength/eigenvalue (*lower*) are shown. **B.** As per panel **A** but for the model results.

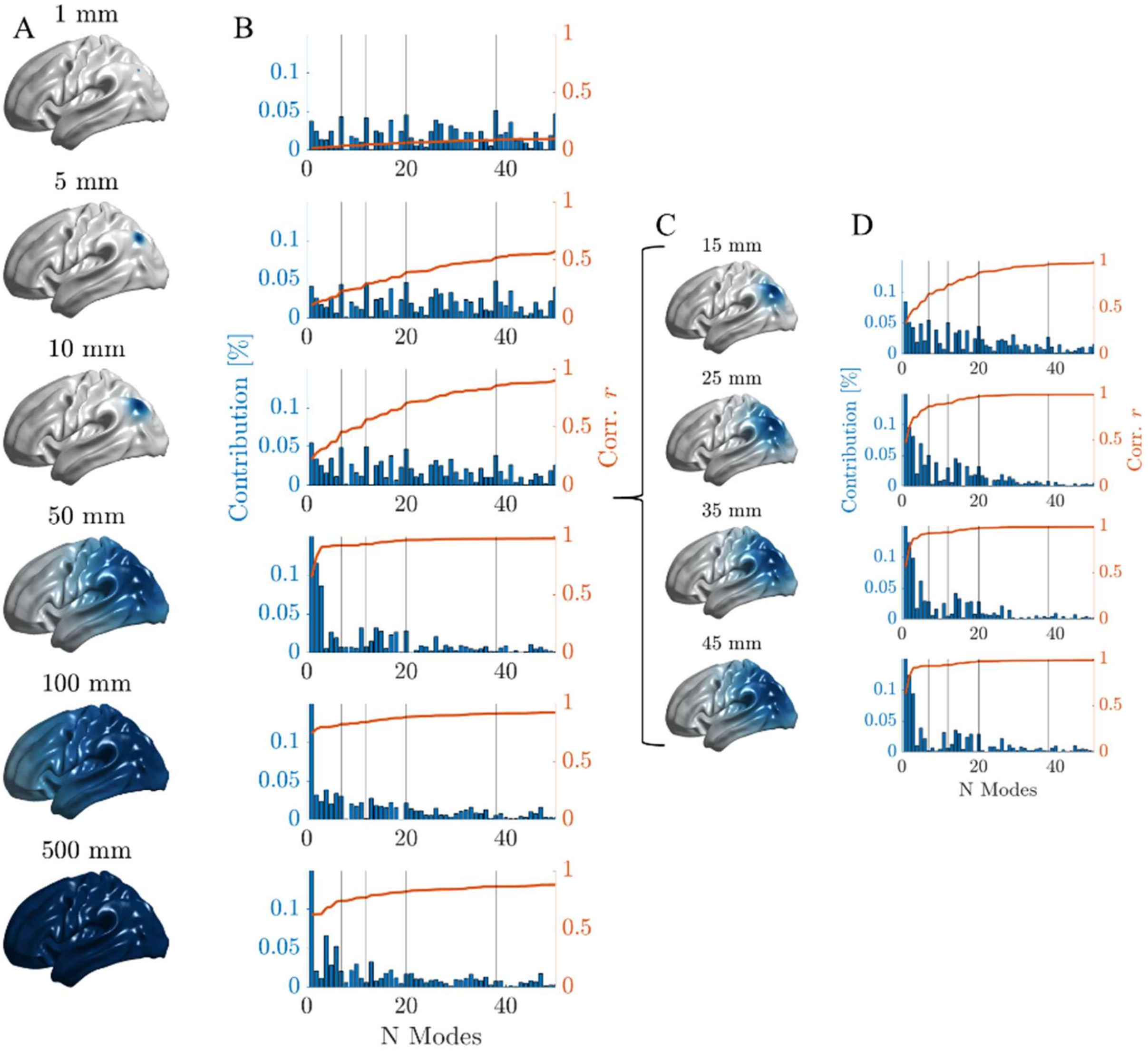


**Supplementary Figure 6:** *Stimulus wavelength affects mode decomposition and overall accuracy.* **A.** The spatial map of a local Gaussian TMS pulse originating from a location on the cortex with different spatial scales $\sigma_x = 1, 5, 10, 50, 100, 500$ mm. **B.** Contribution of the first 50 modes to the spatial map (blue bars), and spatial correlation of the eigenmode reconstruction with the first $N$ modes. Black lines mark representative modes at different spatial scales $\mu = 7, 12, 20, 38$. **C-D.** The same as panels **A** and **B** with spatial scales $\sigma_x = 15, 25, 35, 45$ mm.

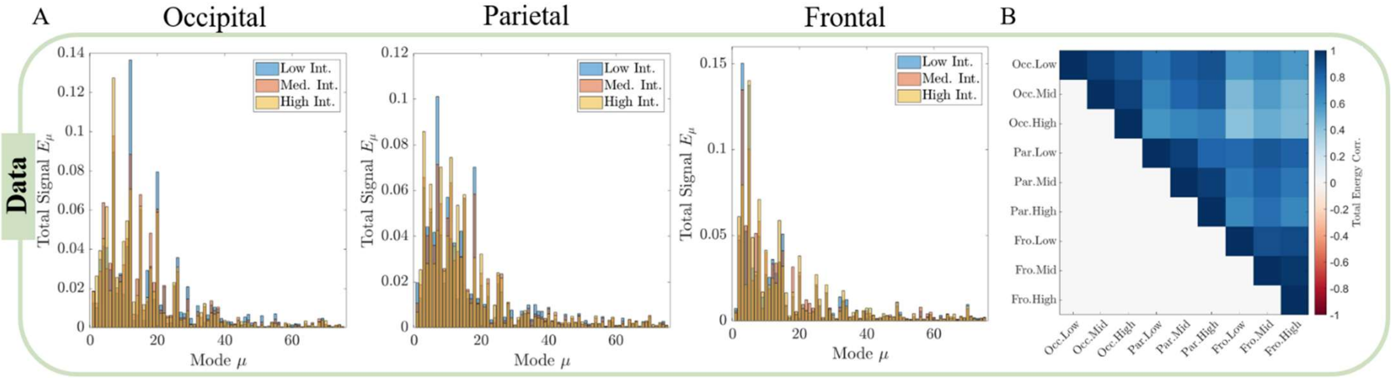


**Supplementary Figure 7:** *Total mode energy in TMS intensity subgroups.* **A.** Fraction of total signal contributed by each mode in the 250 ms after the first global peak $t^*$. For each location, data were split into low, medium, and high intensity trials based on the individual TMS thresholds for participants 1,2,3 (see Supplementary Fig. 12). **B.** Correlation of total signals $E_\mu$ between intensities and locations.

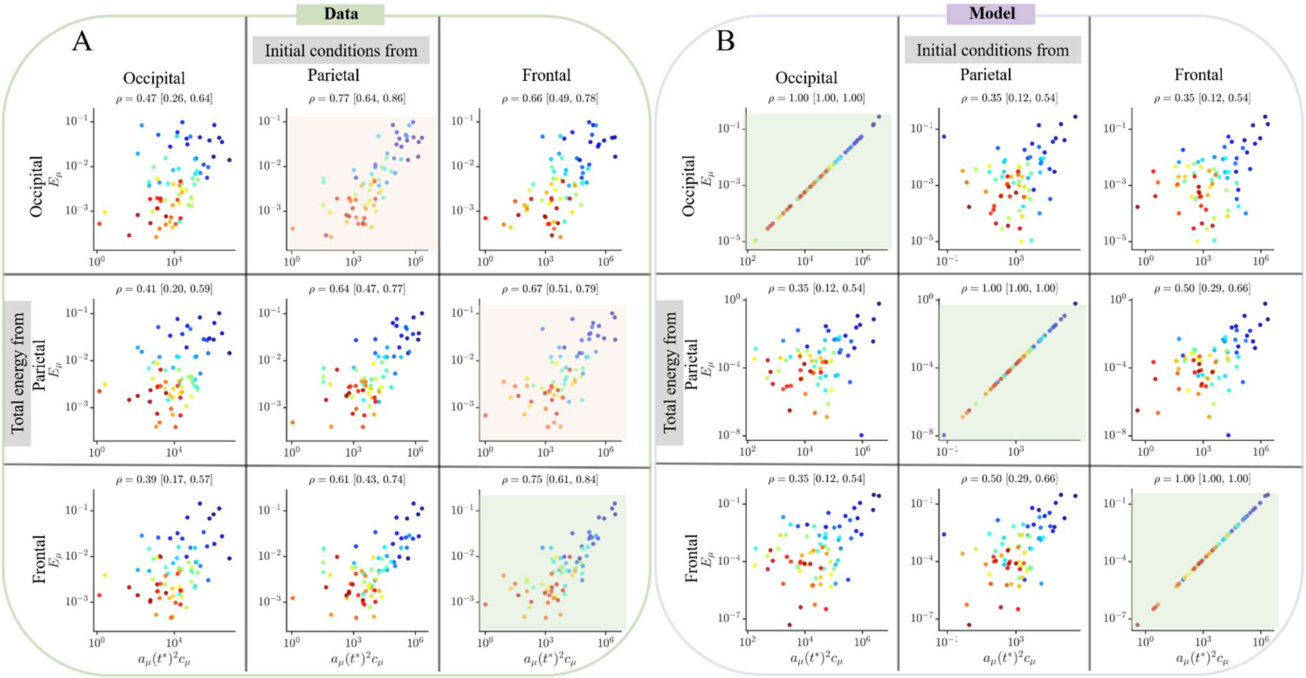


**Supplementary Figure 8:** *Cross-condition predictions of total energy from initial amplitude.* **A.** Relationship between the initial energy injected by TMS into a mode (measured as the amplitude squared at $t^*$) and the total signal in that mode. Initial conditions were selected from the three stimulation sites (columns) to predict the total energy in each location (rows). Congruent conditions are shown on the diagonal, and cross-condition predictions on the off-diagonals. The best predictor is highlighted in orange when it is incongruent, and green when congruent. Spearman's $\rho$ and its 95% confidence interval are shown above each panel. **B.** As per panel **A** but for the model results.

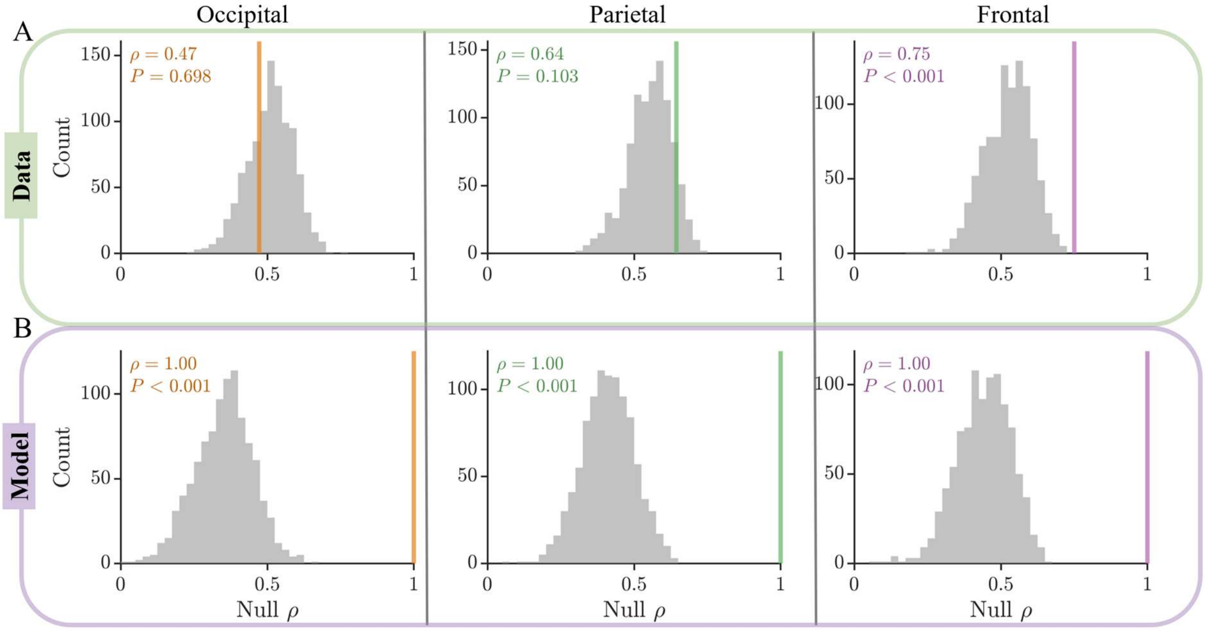


**Supplementary Figure 9:** *Specificity of the initial conditions tested against spatial-autocorrelation-preserving nulls.* **A.** Histogram of N=1000 surrogate initial condition maps found by eigenstrapping applied to the initial conditions of each location. Eigenstrapped initial conditions were used as a null model to predict total energy, and the Spearman rank-correlation $\rho$ is reported. Rank correlation from initial conditions is reported by a vertical line, along with p-value reflecting the percentile of null models with a stronger relationship. **B.** As per panel **A** but for the model results.

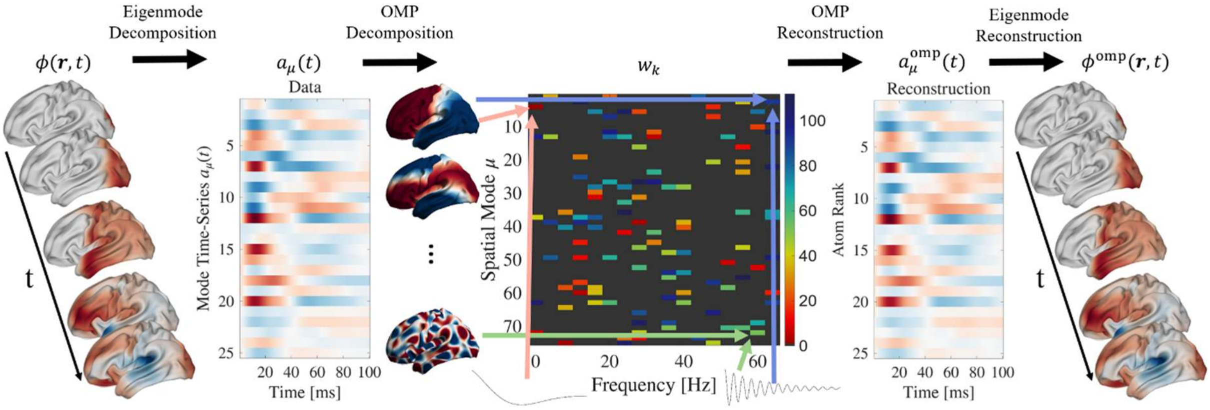


**Supplementary Figure 10**: *OMP decomposition.* Schematic of the orthogonal matching pursuit (OMP) approach. Spatial maps at each point in time are decomposed into mode amplitude time series, $a_\mu(t)$. These time series are decomposed into damped cosine waves. Middle: Spatial eigenmodes (y-axis) and damped cosine waves (x-axis) define atoms (each mode-frequency pair is an atom). We fitted atom weights iteratively, from the highest contribution to the signal, to the lowest. The relative contribution is expressed as the atom rank, where 1 is the spatiotemporal pattern with the largest contribution.

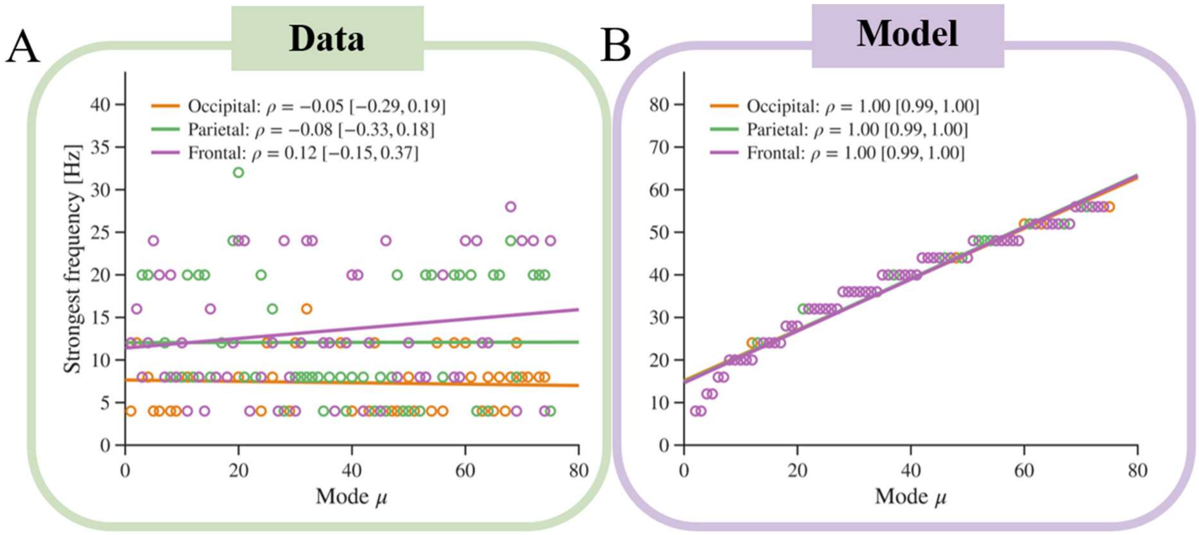


**Supplementary Figure 11:** *Mode-frequency relationship from OMP results.* **A.** For each mode in the empirical OMP decomposition, the frequency of its highest-weighted damped-wave atom. Lines are least-squares fits, shown as a guide; Spearman's ρ and 95% CIs are given in the legend. Modes with no selected atom are omitted. **B.** As per panel **A** but for the model results.

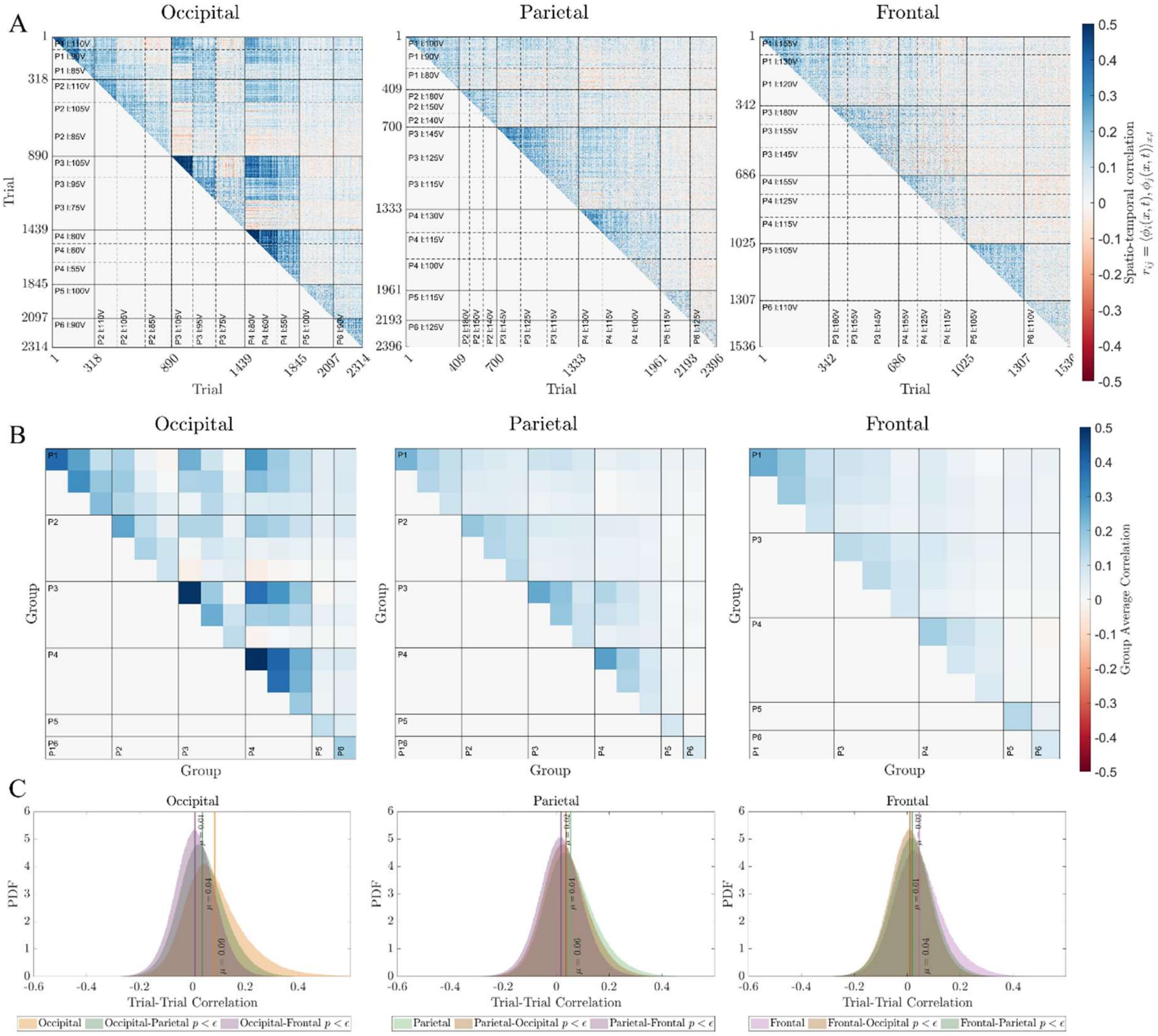


**Supplementary Figure 12:** *Global signal correlation observed across subjects and intensities.* **A.** The space and time averaged correlation between individual TMS-evoked responses in the three locations (averaged over first 250 modes, and 150 ms). Whole-cortex signal in trial $i$ is decomposed into mode time-series $\phi^i(\boldsymbol{x}, t) = \sum_\mu a^i_\mu(t) m_\mu(\boldsymbol{x})$, with mode time series $a^i_\mu(t)$. Space and time average correlation between two trials (quantifying spatiotemporal similarity across trials) is calculated using $r_{ij} = \langle a^i_\mu(t), a^j_\mu(t) \rangle_{\mu,t}$. Solid lines separate trials from different subjects, and dashed lines separate different intensities. TMS induces local activity, while average correlation includes global endogenous activity. Therefore, weak positive correlation reflects shared activity across subjects and intensities. Correlation was anticipated to be higher in the high-intensity trials and within subjects. **B.** The average correlation for trials within each subject-intensity group (dashed-line squares) from panel **A**, quantifying spatiotemporal similarity across intensities (diagonal) and between subjects (off-diagonal). **C.** Distribution of correlations for all trials within the same stimulation location (e.g. “Occipital”), compared with correlations between different locations (e.g. “Occipital-Parietal”). Trial-trial correlation pdf distribution shown, mean for each combination reported, and the two-sample t-test p-value (where $\epsilon = 2 \times 10^{-16}$ is machine epsilon).

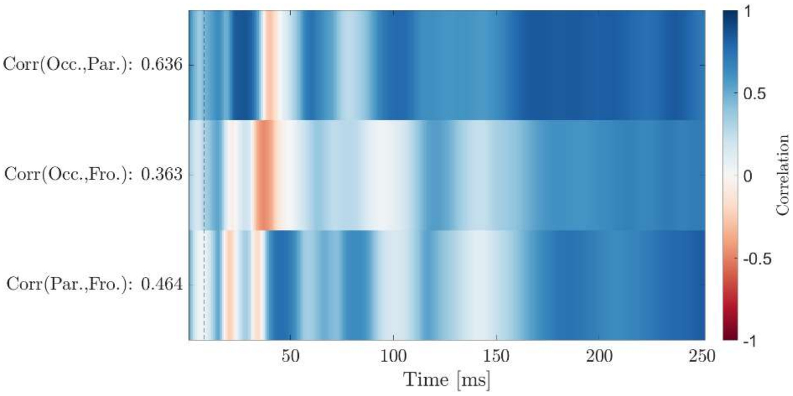


**Supplementary Figure 13:** *Spatiotemporal responses from different areas are distinct.* The spatial correlation (32k vertices) between the grand average neural response to stimulation applied to each location calculated at each time-step. The dashed line represents the start of the artefact-free signal. At different times, the signal exhibits shared (positive correlation) and distinct (uncorrelated/negative correlation) features between grand average responses. The average overall correlation for the first 250 ms is reported on the vertical axis.

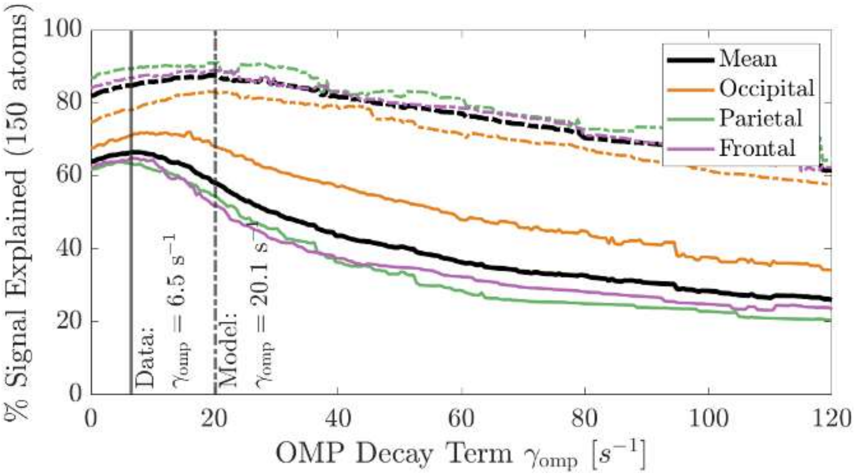


**Supplementary Figure 14:** *Calibrating the OMP decay term.* The percentage of signal explained by 150 atoms fitted to the empirical data (unbroken lines) and models (dashed lines) when using different values of the OMP decay term $\gamma_{\text{omp}}$. The highest-performing value was $6.5\ \text{s}^{-1}$ for the data, and $20.1\ \text{s}^{-1}$ for the models.
